# HERO-ST: structure-conditioned spatial propagation for histology-based prediction of spatial gene expression

**DOI:** 10.64898/2026.12.08.772224

**Authors:** Xiang Chen, Xiaoyu Liu, Zhiyi Xie, Min Li

**Affiliations:** School of Computer Science and Engineering, Hunan University of Science and Technology, Xiangtan, 411201, Hunan, China; Hunan Provincial Key Laboratory of Intelligent Computing and Language Information Processing, Hunan University of Science and Technology, Xiangtan, 411201, Hunan, China; School of Computer Science and Engineering, Central South University, Changsha, 410083, Hunan, China

**Keywords:** spatial transcriptomics, histopathology, gene-expression prediction, graph neural networks, tissue interfaces, spatial smoothing

## Abstract

Spatial transcriptomics delivers detailed molecular measurements of tissue architecture, yet its throughput limits how much tissue can be assayed, motivating gene expression prediction directly from routine haematoxylin and eosin (H&E) histology. Standard graph-based methods can over-smooth molecular transitions across heterogeneous tissue interfaces. We present HERO-ST, an image-to-expression framework combining deep histopathology features, residual graph propagation, a privileged expression teacher, and a local-difference objective. In a patient-disjoint benchmark of 20 held-out clear-cell renal cell carcinoma patients, HERO-ST achieved lower boundary contrast error (BCE) on independently defined interfaces than protocol DeepSpot, ResSAT, and DANet, while improving global correlation over protocol DeepSpot. Against backbone- and budget-matched DeepSpot, HERO-ST retained lower interface BCE, with a modest global-correlation difference favouring DeepSpot. Across 312 common genes, an average of 77.5% of analysable genes per patient showed positive correlation effects over protocol DeepSpot. Component ablations supported contributions from the training objectives to interface BCE and global correlation. In a secondary analysis of six HER2 sections, HERO-ST had the highest mean agreement with pathologist-annotated domains among the evaluated prediction methods (adjusted Rand index 0.1674; normalised mutual information 0.2261). These findings highlight the value of assessing interface fidelity alongside global accuracy in histology-based spatial gene expression prediction.

## Introduction

Spatial transcriptomics measures gene expression while retaining two-dimensional coordinates in intact tissue sections [1, 2]. Paired with histopathology, it has become a common way to study tissue microenvironments and disease processes in oncology and neuroscience [3, 4]. Sequencing- and imaging-based platforms, however, remain expensive, require specialized facilities and strict tissue preservation, consume tissue material, and offer limited throughput [5, 6]. Large patient cohorts and retrospective clinical biobanks are therefore difficult to profile at scale.

Predicting spatial gene expression from routine H&E-stained histopathology images avoids additional sequencing and can reuse slides already held in clinical archives and biobanks.

H&E stains record the morphology and tissue architecture that correlate with molecular state. Early convolutional neural networks predicted spot-level expression from isolated local image patches (e.g., ST-Net [7]). Subsequent methods strengthened image–expression alignment through contrastive cross-modal retrieval (BLEEP [8]), multimodal contrastive learning (mclSTExp [9]), image-centric contrastive imputation (HECLIP [10]), and single-cell-reference-informed expression prompts (SciSt [11]). HisToGene instead treats spots as Vision Transformer tokens with spatial positional encodings, so neighbouring patches can interact without an explicit spatial graph [12]. These approaches improve global image–expression correspondence through visual, positional, or biological priors, but none performs explicit neighbourhood aggregation on a spatial graph.

Because local transcriptomes depend on surrounding tissue, later methods added spatial context through graph attention, neighbourhood aggregation, and multi-scale views (e.g., Hist2ST [13], THItoGene [14], DeepSpot [15], ResSAT [16], DANet [17], TRIPLEX [18], and related graph fusion models [19, 20]). Aggregating representations across spatial neighbours can improve predictive correlation within homogeneous tissue compartments. In complex tissues, however, coordinate neighbourhoods frequently cross distinct histological compartments, such as tumour margins, stromal bands, immune infiltration zones, and necrotic boundaries. Uniform or unweighted message aggregation then pulls neighbouring representations toward local averages, an effect known in graph learning as over-smoothing [21, 22, 23]. Attention-based and multi-scale architectures are not equivalent to isotropic graph convolution, and whether neighbourhood context preserves sharp expression changes at independently defined interfaces remains largely untested. DeepSpot and TRIPLEX, for example, use neighbourhood or multi-resolution context, yet standard protocols still score them mainly by whole-section correlation. Evaluation that relies exclusively on whole-section correlation can therefore reward spatial smoothing while obscuring the attenuation of local molecular boundaries that spatial maps are intended to resolve.

To evaluate molecular transitions directly, we use boundary contrast error (BCE) to compare predicted and measured expression jumps across interfaces selected independently of model predictions. We report BCE alongside global correlation under a patient-disjoint protocol with patient-level aggregation. On a separate HER2 cohort, agreement with pathologist-annotated domains (ARI/NMI) provides a complementary assessment of predicted spatial organisation.

We developed **HERO-ST** (**H**istology-guided **E**xpression **R**econstructi**o**n for **S**patial **T**ranscriptomics), a structure-conditioned spatial propagation framework designed to use morphology to modulate graph message passing and limit attenuation of local expression differences at tissue interfaces. HERO-ST operates on a coordinate-based spatial graph, using frozen morphological representations from the pathology foundation model Phikon-v2 [24]. Rather than aggregating neighbours uniformly, it learns non-negative edge weights that combine morphological cosine similarity with destination-side attenuation and complexity penalties; a monotone destination gate then suppresses incoming messages as the learned attenuation score grows. During training, a privileged expression encoder acts as an always-on teacher, aligning image and expression representations through consistency and cross-modal InfoNCE. The objective also includes a structure-aware hard-negative contrast loss and a local-difference preservation loss that matches predicted and measured expression jumps across all training edges. Molecular measurements therefore guide representation learning at training time, but inference uses only H&E image patches and spot coordinates.

Our contributions are threefold:

1. **HERO-ST**, a structure-conditioned framework that combines residual spatial propagation, morphology-modulated message passing, and local-difference-preserving and cross-modal training objectives;
2. an interface-centric evaluation protocol centred on BCE, which reports error at independently defined molecular interfaces alongside global transcriptomic accuracy, with a complementary pathology-domain agreement assessment on an external cohort;
3. backbone- and budget-matched comparisons and component ablations that distinguish experimentally supported effects from architectural design hypotheses.

## Materials and methods

### Dataset description and data preprocessing

The primary evaluation cohort consisted of 24 Kidney Visium clear-cell renal-cell carcinoma (ccRCC) sections from 24 distinct patients in HEST-1k. We fixed five patient-disjoint splits by seeds 0–4, each with 12 training, six validation, and six test patients; their test sets together covered 20 patients. Two additional cohorts used the same HERO-ST configuration: the HER2 source-domain series of 36 legacy Spatial Transcriptomics sections from eight patients in the Andersson HER2-positive breast-cancer study, with three to six serial sections per patient, and Brain EPM of 14 Visium sections from ten patients. These cohorts serve as internal smoothing controls and protocol-matched literature reimplementations. Eight HER2 sections carried spot-level pathology annotations; six comparator-aligned sections (B1, C1, D1, E1, F1, and G2) formed the primary spatial-domain analysis, with A1 and H1 added only in a sensitivity analysis. All cohorts used the same preprocessing: we normalized raw counts within each spot to a library size of 10,000, applied a log(1+x) transform, fitted gene means and standard deviations on training spots only and applied them unchanged to validation and test data, and selected the 512 genes with highest log-expression variance from training sections only. We matched H&E patches to expression barcodes, converted them to RGB tensors in [0,1], and resized them to 224×224 pixels. Each slide formed one coordinate graph, with no spot split across folds, and we checked patient and slide identifiers for disjointness before model construction. Cohort identifiers, the Kidney unit-count amendment, and additional leakage checks are recorded in Supplementary Note S1.

### Overview of HERO-ST

HERO-ST starts from a specific tension: neighbourhood information is useful, yet pooling it uniformly blurs the sharp molecular transitions across heterogeneous tissue interfaces (Fig. 1A). This led to our design hypothesis: morphology should control how messages propagate, rather than merely serve as an input feature (Fig. 1B). Frozen Phikon-v2 patch features and a coordinate graph feed learned non-negative edge weights that first combine spatial proximity with morphological similarity and then discount both by a destination-side attenuation score and a complexity penalty. A monotone gate at the destination scales down incoming messages as the attenuation score grows, while the residual path keeps each spot’s own representation, so a spot can still supply its neighbours even when it receives less. During training, a privileged expression encoder provides expression embeddings and teacher targets. A structure-aware hard-negative term pulls neighbouring embeddings together on edges where attenuation and expression differences are small, and pushes them apart where both are large; the local-difference term matches predicted expression jumps to the measured ones across every training edge (Fig. 1C). At inference the molecular branch is dropped, and predictions rely on H&E patches and spot coordinates alone.

**Figure 1.**
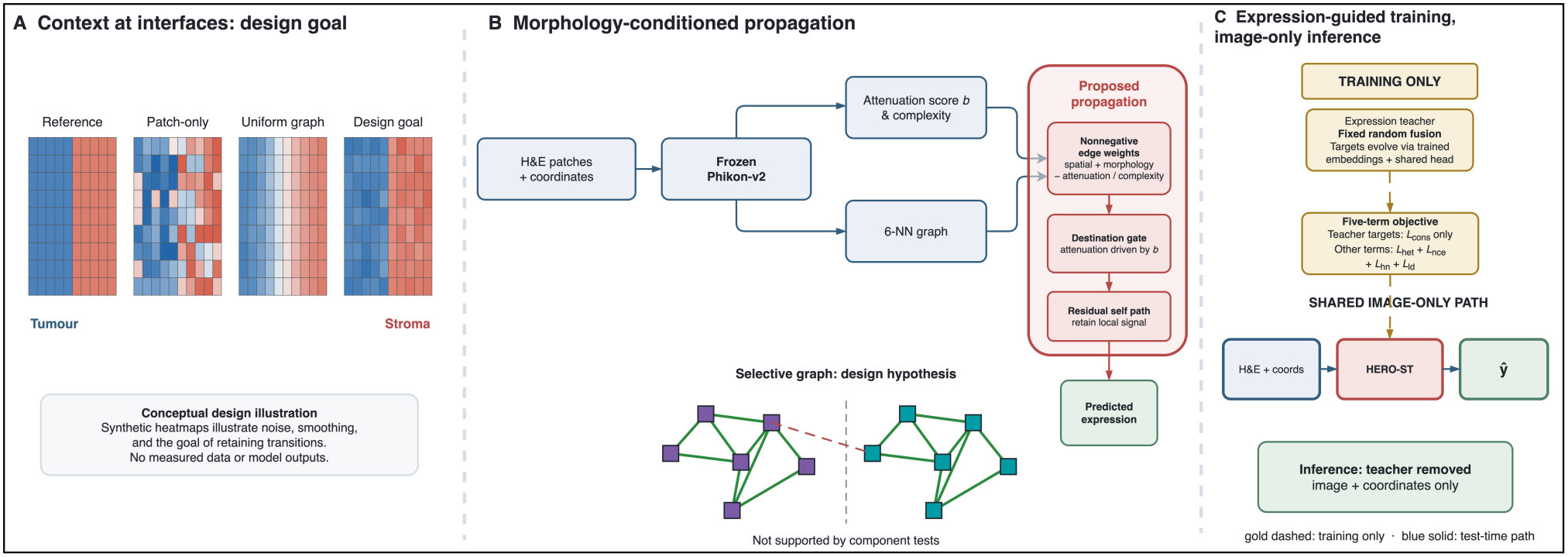
HERO-ST design hypothesis and train–test protocol. (A) Conceptual maps illustrate neighbourhood blurring and the intended design goal; they are synthetic illustrations, not model predictions. (B) Frozen image features feed non-negative morphology-conditioned edge weights, a destination gate driven by attenuation score *b*_*j*_, and a residual self path. The selective-propagation sketch represents the design hypothesis: the component tests detected no independent edge-weight or gate contribution, and *b*_*j*_ did not track molecular interfaces. (C) Measured expression supplies embeddings, teacher targets, and edge-local objectives during training. Teacher fusion parameters remain at random initialization, while embeddings and the shared prediction head train. Inference uses haematoxylin and eosin (H&E) patches and coordinates alone.

### Morphology-conditioned propagation

#### Notation

A section contains *N* spots and *G* target genes, with image patches **X**, coordinates **R** = [**r**_1_, …, **r**_*N*_ ]^⊤^, and normalized measured expression **Y** = [**y**_1_, …, **y**_*N*_ ]^⊤^ ∈ ℝ^*N×G*^. Bold uppercase symbols denote matrices, bold lowercase symbols spot-level vectors, and ordinary lowercase symbols scalars; *i, j, k* index spots, *g* genes, and *r* layers.

A frozen Phikon-v2 encoder maps each patch **x**_*i*_ to a 1,024-dimensional representation, which we project to **f**_*i*_ ∈ ℝ^*D*^ with *D* = 256. We keep the backbone frozen for two reasons. Each split provides only 12 training sections, so fine-tuning a 303M-parameter encoder would risk overfitting; freezing keeps the fitted parameters at roughly 1.73M and lets us cache the image features. A fixed backbone also guarantees that HERO-ST, its internal controls, and the backbone-matched DeepSpot and mclSTExp variants share identical features. A trainable morphology head maps **f**_*i*_ to the graph input **z**_*i*_ ∈ ℝ^*D*^, and two lightweight heads produce a propagation-attenuation score *b*_*i*_ ∈ (0, 1) and a complexity score *c*_*i*_ ∈ (0, 1). Neither head receives proxy supervision; both are updated only by the task losses, so the scores act as learned attenuation scalars rather than detectors of histological boundaries (Supplementary Note S9).

Each section forms a directed six-nearest-neighbour graph *G* = (*V, ℰ*), where (*i, j*) ∈ *ℰ* carries a message from source *i* to destination *j*, and *N*_*i*_ collects the outgoing neighbours of *i*. From the spot coordinates and graph inputs we define four edge quantities: the spatial proximity *p*_*ij*_, the morphology cosine *χ*_*ij*_, an unnormalized score *q*_*ij*_, and the source-normalized weight *α*_*ij*_ :

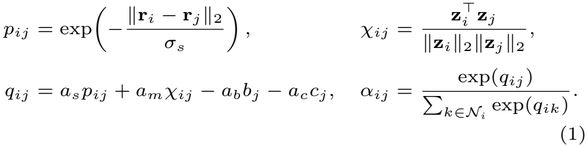

Here *σ*_*s*_ = 3, and each coefficient is *a*_*u*_ = softplus(*ã*_*u*_) ≥ 0 for *u* ∈ {*s, m, b, c*}, built from an unconstrained trainable *ã*_*u*_: proximity and morphology can only raise an edge score, while the destination attenuation and complexity scores can only lower it. Weights are normalized over the edges leaving the same source spot. With 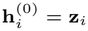 and 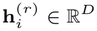 the layer-*r* representation, the message to destination *j*, its gate, and the residual update are

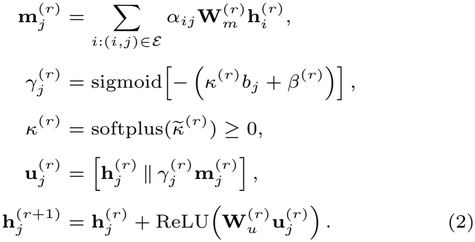

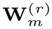 and 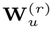 are learned projections, *β*^(*r*)^ is a learned bias, and ∥ denotes concatenation. Since 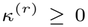, 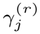 decreases monotonically as the destination attenuation score *b*_*j*_ grows. The model uses *L* = 2 layers and outputs 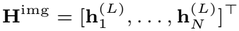. We place the gate at the destination so that incoming context is attenuated at the receiving spot while the spot still serves as a source for its neighbours.

### Privileged expression teacher and training objective

The privileged expression encoder is active only during training. A trainable Linear–ReLU–Linear network maps **Y** to expression embeddings **H**^expr^ ∈ ℝ^*N×D*^, and the teacher mean is 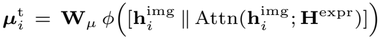, where Attn is cross-attention, *ϕ* is a fusion MLP, and **W**_*µ*_ is the shared expression head. Attn and *ϕ* receive no gradient and stay at their random initialization, so no loss directly trains the teacher prediction path; its targets still drift as the image embeddings, the InfoNCE-trained expression embeddings, and the shared prediction head change (Supplementary Table S10). The image path maps **H**^img^ to the test-time predictive mean ***µ*** ∈ ℝ^*N×G*^ and a bounded log-variance ***l*** ∈ [−8, 8]^*N×G*^, with row vectors ***µ***_*i*_, 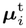, ***l***_*i*_ and entries *µ*_*ig*_, 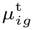, *l*_*ig*_. At inference, the expression encoder and teacher are removed.

### Heteroscedastic regression

The primary term is a Gaussian negative log-likelihood on the *N × G* prediction,

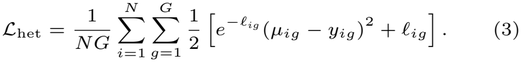

Here *y*_*ig*_ is the normalized measured expression; the term allows higher predictive variance for gene–spot pairs that remain noisy given morphology.

#### Teacher consistency

The image-only mean is pulled toward the detached teacher mean,

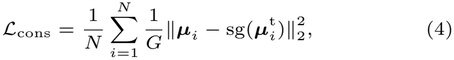

where sg(*·*) is the stop-gradient operator and 1*/G* averages over genes; the teacher is always on, so all *N* spots receive equal weight.

#### Cross-modal InfoNCE

Image and expression embeddings of the same spot are aligned against all *N* spot candidates in the section. Let 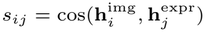 be their cosine similarity and let *τ* = 0.1 be the temperature. Then

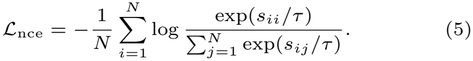

This transfers molecular identity into **H**^img^ without exposing **Y** at test time.

#### Structure-aware hard-negative contrast

For each spatial edge (*i, j*) ∈ *ℰ*, define the image-embedding distance 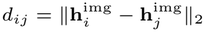, pair attenuation score 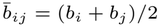, and measured expression difference *δ*_*ij*_ = ∥**y**_*i*_ − **y**_*j*_ ∥_2_. Let 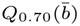 and *Q*_0.70_(*δ*) denote their empirical 70th percentiles over *ℰ*. The positive and hard-negative edge sets are 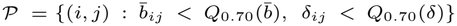 and 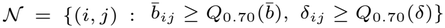. With margin *m* = 1,

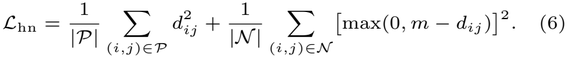

The first term contracts edges in *𝒫*; the hinge keeps edges in *𝒩* at least *m* apart.

#### Local-difference preservation

For every (*i, j*) ∈ *ℰ*, the predicted difference ***µ***_*i*_ − ***µ***_*j*_ is matched to the measured difference **y**_*i*_ − **y**_*j*_, with edge weight 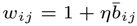, *η* = 3:

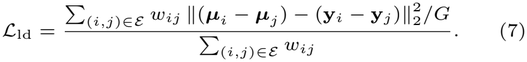

#### Training versus evaluation edges

*ℒ*_hn_ selects training edges using attenuation scores and measured expression; *ℒ*_ld_ uses all training graph edges with attenuation-dependent weights. Evaluation interfaces are selected on held-out slides using measured-expression principal component analysis (PCA) with a train-fitted basis and threshold, without HERO-ST outputs. Held-out-gene and pathologist-defined interfaces provide secondary checks.

#### Total loss

These terms are combined with fixed weights

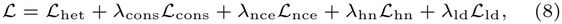

where *λ*_cons_ = 1.0, *λ*_nce_ = 0.5, *λ*_hn_ = 1.0, and *λ*_ld_ = 4.0; the same objective was used for all cohorts (optimization details in Supplementary Note S2).

### Experimental design and evaluation protocol

#### Prediction task

HERO-ST maps (**X, R**, *𝒢*) to ***µ*** ∈ ℝ^*N×G*^; **Y** enters only through the teacher and training losses.

#### Evaluation metrics

The primary Kidney local metric is BCE on independently defined molecular interfaces: for an interface edge set *ℰ*^*^, 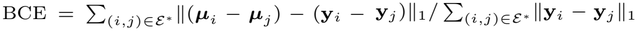. A predictor whose neighbouring spots never differ (zero predicted jump) therefore obtains BCE = 1.0; values above 1.0 mean that the predicted jumps add error relative to predicting no jump at all, and values below 1.0 mean that they are, on balance, informative. The secondary global metric is whole-section mean per-gene Pearson correlation coefficient (PCC); global mean absolute error (MAE) is a secondary check outside the primary decision rule. HER2 spatial domains are scored against pathologist annotations with the adjusted Rand index (ARI) and normalised mutual information (NMI). Direction cosine and jump retention are descriptive decompositions of interface error (Supplementary Note S4).

#### Statistical inference and baseline protocol

Metrics and paired effects are computed within each seed–section test pair, then averaged over available test seeds within sections and sections within patients, with equal patient weights. The five splits yield 30 test seed–section pairs across 20 patients, rather than five test predictions for every patient. Uncertainty uses patient-resampled bias-corrected and accelerated (BCa) bootstrap 95% intervals and exact sign-flip tests (Supplementary Note S4). Baselines share splits, normalization, and training-only highly variable gene (HVG) panels; Supplementary Table S7 documents departures from published configurations. Thirteen new component variants, the prior local-difference ablation, matched DeepSpot comparators, interface decompositions, and six markers provide secondary evidence (Supplementary Notes S3, S5, and S9).

## Results

### HERO-ST balances interface fidelity and global accuracy across diverse baselines

We asked whether HERO-ST could reduce interface error without giving up whole-section predictive accuracy, on 24 Kidney ccRCC sections from HEST-1k. Five patient-disjoint folds from seeds 0–4 left 20 held-out test patients, weighted equally. HERO-ST was compared with six external baselines grouped by modelling strategy: DeepSpot, ResSAT, and DANet for neighbourhood aggregation, HECLIP and mclSTExp for image–expression alignment, and TRIPLEX for multiresolution context. The first three formed the primary comparison set; the rest ran as contextual comparisons under identical splits, normalization, and training-only gene panels (Fig. 2B–C; Supplementary Table S5).

**Figure 2.**
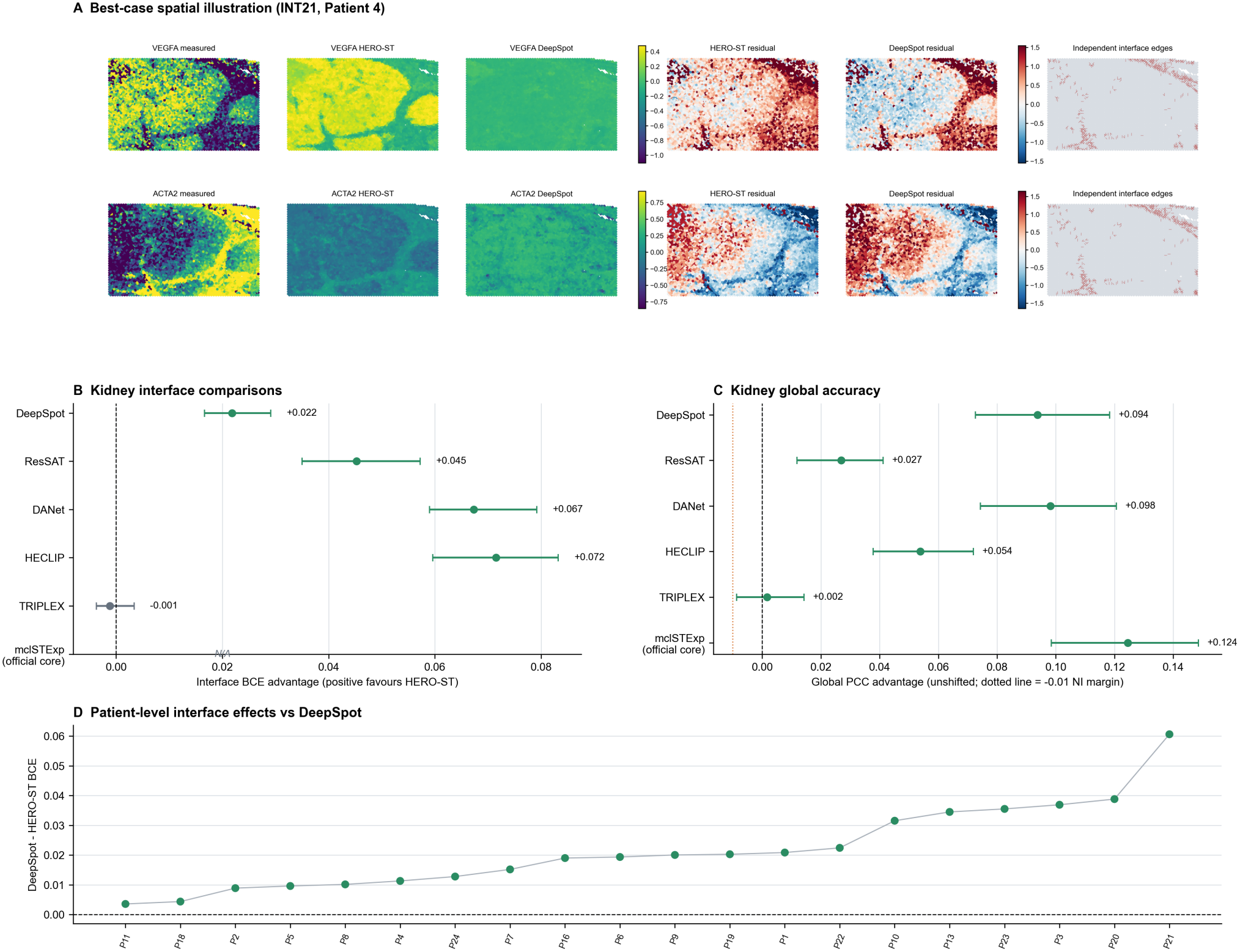
Spatial illustration and all-baseline Kidney overview. (A) Measured expression, HERO-ST, DeepSpot, signed prediction-minus-measurement residuals, and independently defined molecular-interface edges for VEGFA and ACTA2 on test section INT21 (Patient 4). Expression colour scales are shared within each gene; HERO-ST and DeepSpot residuals share a zero-centred scale fixed at the pooled 95th percentile of absolute residual magnitude. (B) Interface boundary contrast error (BCE) effects for the six external Kidney baselines; positive values favour HERO-ST. mclSTExp is marked “not evaluated” because its frozen official-core comparison did not include interface BCE. (C) Unshifted global Pearson correlation coefficient (PCC) effects; the dotted line is the –0.01 margin. Adding 0.01 gives the margin-adjusted estimands used for DeepSpot, ResSAT, DANet, HECLIP, and TRIPLEX inference; mclSTExp uses a separate PCC comparison. Points in B–C are equal-weight patient means with patient-level bias-corrected and accelerated (BCa) 95% confidence intervals (CIs). Exact tests and multiplicity decisions are in Supplementary Table S5. (D) Patient-level DeepSpot interface effects (20/20 positive).

Two complementary axes defined success: BCE along molecular interfaces chosen independently of HERO-ST predictions, from ground-truth expression principal components (Supplementary Note S4), and whole-section mean per-gene PCC.

HERO-ST had lower interface BCE than DeepSpot, ResSAT, DANet, and HECLIP, no detectable interface-BCE difference against TRIPLEX, and global PCC point estimates in its favour against all six baselines, though the unshifted TRIPLEX interval crossed zero. For the mclSTExp official core, whose frozen comparison did not evaluate interface BCE, the patient-level global PCC advantage was +0.12448 (95% CI 0.09843–0.14861; Holm-adjusted two-sided *p* = 1.53 *×* 10^−5^).

Against protocol DeepSpot, which models neighbourhood context explicitly, HERO-ST met both pre-specified criteria: interface BCE fell at *α* = 0.025 while global PCC stayed within a 0.01 margin. The patient-level BCE reduction was 0.02179 (95% CI 0.01663–0.02907; one-sided exact *p* = 9.54 *×* 10^−7^), the margin-adjusted PCC effect 0.10378 (95% CI 0.08259–0.12829; *p* = 9.54 *×* 10^−7^), and the unshifted PCC gain 0.09378. All 20 held-out patients favoured HERO-ST on interface BCE (Fig. 2D), and 19 of 20 on global PCC.

Protocol DeepSpot runs on frozen Inception-v3 features for 10 training epochs, whereas HERO-ST uses frozen Phikon-v2 for 30; to separate method from capacity, we retrained DeepSpot with matched backbones and budgets under identical splits, targets, and seeds (Supplementary Table S8). Matching the backbone alone lifted DeepSpot’s global PCC from 0.0253 to 0.0974, and matching the budget as well brought it to 0.1281, just above HERO-ST’s 0.1190 (Holm-adjusted *p* = 0.046). HERO-ST’s interface BCE advantage never wavered: it stayed at +0.01686 (95% CI 0.01147–0.02378) across 20/20 patients. Matching capacity and training budget therefore reversed the global PCC ordering without removing HERO-ST’s interface BCE advantage.

HERO-ST beat ResSAT and DANet decisively: all four one-sided tests survived Holm correction, with interface BCE lower by 0.04524 and 0.06731 and margin-adjusted global PCC higher by 0.03686 and 0.10822. HECLIP trailed on both metrics, by 0.07151 and 0.06381. Native-view TRIPLEX came closest: its interface BCE was statistically indistinguishable (effect −0.00120; 95% CI −0.00372 to 0.00338; *p* = 0.738), while its margin-adjusted global PCC still fell short by 0.01165 (95% CI 0.00127–0.02426; *p* = 0.033). Across the evaluated baselines, HERO-ST had lower interface BCE than protocol DeepSpot, ResSAT, DANet, and HECLIP, with no detectable difference against TRIPLEX. Global PCC point estimates favoured HERO-ST against these baselines, whereas matched DeepSpot had higher PCC.

Fig. 2A shows the best-case held-out section INT21 under our pre-specified six-marker criterion, where measured VEGFA and ACTA2 are spatially compartmentalized and HERO-ST retains more of their contrast than DeepSpot in this preselected best-case example; signed residual maps give a local error view. Supplementary Figure S8 extends the comparison to all six baselines. In the representative case INT19 (Patient 6, Fig. 3), HERO-ST reached VEGFA and ACTA2 PCC of 0.39 and 0.10, versus 0.02 and 0.00 for DeepSpot. Neither method recovered these markers on the failure case INT7 (Patient 18; Supplementary Figure S10).

**Figure 3.**
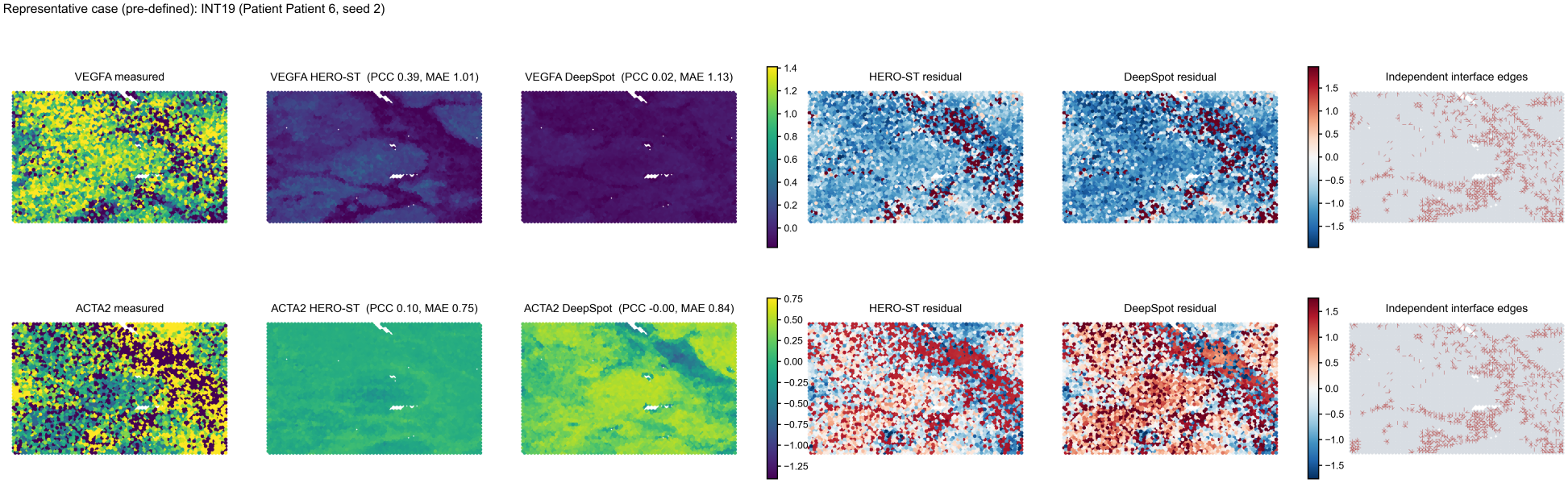
Representative Kidney case. Measured expression, HERO-ST, DeepSpot, signed prediction-minus-measurement residuals, and independently defined molecular-interface edges for VEGFA and ACTA2 on test section INT19 (Patient 6; 4,948 spots; 1,745 interface edges). Patient-level heatmaps are in Supplementary Figures S1–S2. Per-map Pearson correlation coefficient (PCC) and mean absolute error (MAE) are printed in the titles; the failure case INT7 is shown in Supplementary Figure S10.

### Interface performance across comparators and boundary definitions

The DeepSpot comparisons showed a relative interface BCE advantage even after matching backbone and training budget. We next examined what that difference means for predicted expression jumps and whether it persists under alternative interface definitions. On the primary Kidney interfaces, HERO-ST had lower mean BCE than protocol DeepSpot (1.0029 versus 1.0247; zero-jump reference, 1.0), a patient-level advantage of +0.0218 (*p <* 10^−5^; Table 1). Both means remain above the zero-jump reference, so the relative reduction does not indicate that HERO-ST recovers measured interface jumps in absolute terms. The decomposition shows that jump retention was also lower for HERO-ST than for protocol DeepSpot (0.052 versus 0.093), while direction cosine (0.091 versus 0.027; *p <* 10^−3^) and measured-jump-weighted sign agreement (0.553 versus 0.517) favoured HERO-ST. When protocol DeepSpot’s total jump mass was rescaled to match HERO-ST’s, the BCE advantage fell to +0.0083 (*p* = 0.0007; Table 1). This residual is consistent with a directional contribution, but the rescaling is a descriptive diagnostic, not a causal partition of the BCE difference (Supplementary Note S9).

**Table 1.**
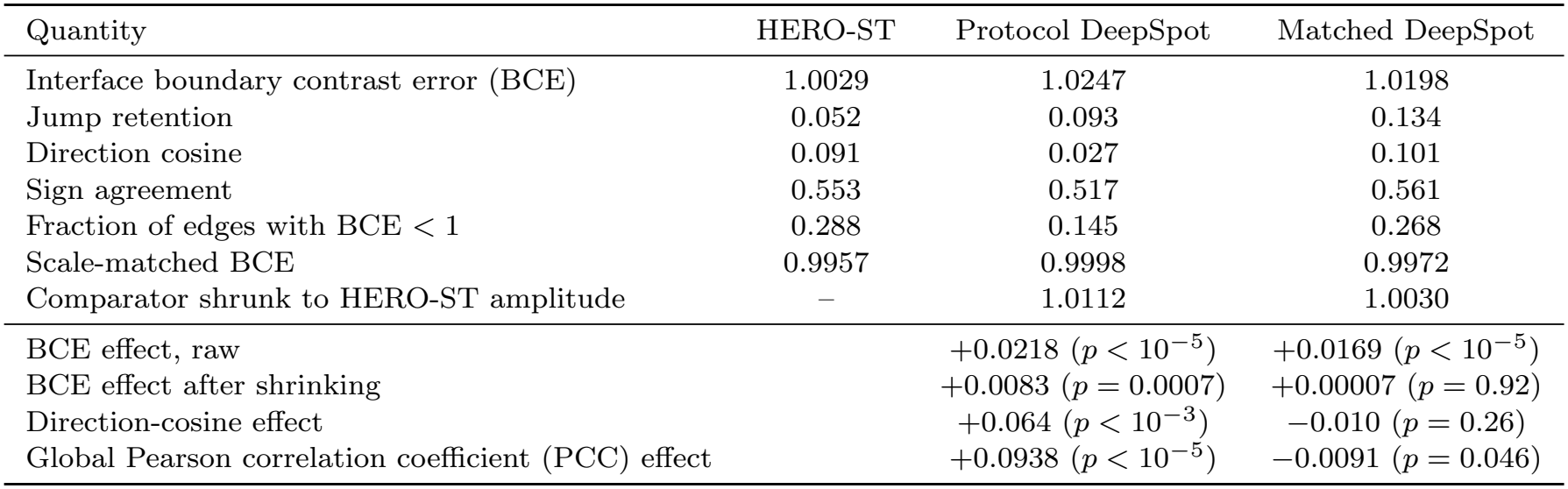
Boundary contrast error (BCE) diagnostics on the primary Kidney interfaces (five seeds, 20 patients). Comparators are protocol DeepSpot (Inception-v3, 10 epochs) and matched DeepSpot (Phikon-v2, 30 epochs). Positive effects favour HERO-ST; *p* values are unadjusted exact two-sided patient-level sign-flip tests, except for matched global Pearson correlation coefficient (PCC) (*p* = 0.046), which reports the Holm-adjusted value across the three new DeepSpot variants in Table S8. Direction-cosine and shrunk-boundary contrast error (BCE) tests are unadjusted. Sign agreement is measured-jump-weighted. Scale-matched BCE uses each model’s own *L*_1_-optimal scalar fitted to measured test jumps post hoc, an oracle diagnostic. “Shrunk” matches comparator jump mass to HERO-ST’s; definitions are in Supplementary Note S9.

The comparison changes when backbone and training budget are matched. HERO-ST’s interface BCE remained lower than matched DeepSpot’s (1.0029 versus 1.0198; advantage +0.0169, *p <* 10^−5^), but direction cosine (0.091 versus 0.101; *p* = 0.26) and measured-jump-weighted sign agreement (0.553 versus 0.561) did not favour HERO-ST. After matching total jump mass, the residual BCE difference was +0.00007 (*p* = 0.92; Table 1). Thus, the decomposition does not identify a directional advantage over the matched comparator; rescaling alone cannot determine which amplitude or variance properties explain the remaining raw BCE difference. Matched DeepSpot also had higher global PCC by 0.0091 (Holm-adjusted *p* = 0.046; Table 1). In a separate secondary comparison with protocol DeepSpot, global MAE did not differ detectably (HERO-ST 0.81062 versus protocol DeepSpot 0.80800; *p* = 0.816; Supplementary Figure S7).

We assessed how sensitive the interface result was to alternative edge definitions. On held-out-gene interfaces, whose genes were not predicted by either model, the edge set overlapped the primary interfaces by a mean Jaccard index of 0.48; HERO-ST’s BCE advantage was +0.01864 over protocol DeepSpot (95% CI 0.01423–0.02507; 20/20 patients) and +0.01845 over matched DeepSpot (Supplementary Note S9). This check reduces dependence on the predicted gene panel, though it does not make the held-out-gene interfaces independent of all training signals. In the exploratory HER2 analysis using pathologist-defined edges, mean BCE was 1.0119 for HERO-ST, versus 1.2374 for ST-Net, 1.0322 for HisToGene, and 1.0282 for BLEEP (Supplementary Table S9); this small, separate cohort provides a complementary check rather than confirmation of the Kidney effect.

Finally, lower interface BCE should not be read as evidence that gains are specific to interfaces. Across seven interface-versus-interior comparisons, only the uniform GCN showed a significantly larger interface than interior gain after Holm adjustment (*p* = 9.15 *×* 10^−4^); for protocol DeepSpot, the difference was +0.00359 (*p* = 0.125). Across all edges, HERO-ST’s BCE advantage over protocol DeepSpot was present in each train-frozen contrast stratum, but did not increase significantly with contrast (trend *p* = 0.070; Supplementary Figure S9). Together, these analyses support a relative interface-BCE advantage under the tested Kidney evaluation, while absolute jump recovery remains limited and concentration of gains at interfaces is not established.

### Component ablations identify contributions from training objectives

The interface comparisons showed a relative advantage but did not identify which model components contributed. Backbone-matched comparisons narrowed, but did not close, the gap with mclSTExp: after replacing its DenseNet-121 with frozen Phikon-v2 features, HERO-ST retained a global PCC advantage of +0.0941 (95% CI 0.0725–0.1118) and a homogeneous-region PCC advantage of +0.0722 (95% CI 0.0527–0.0890; Fig. 4A). This backbone-matched comparison does not isolate the propagation mechanism from the training objectives, which differ between the two models.

**Figure 4.**
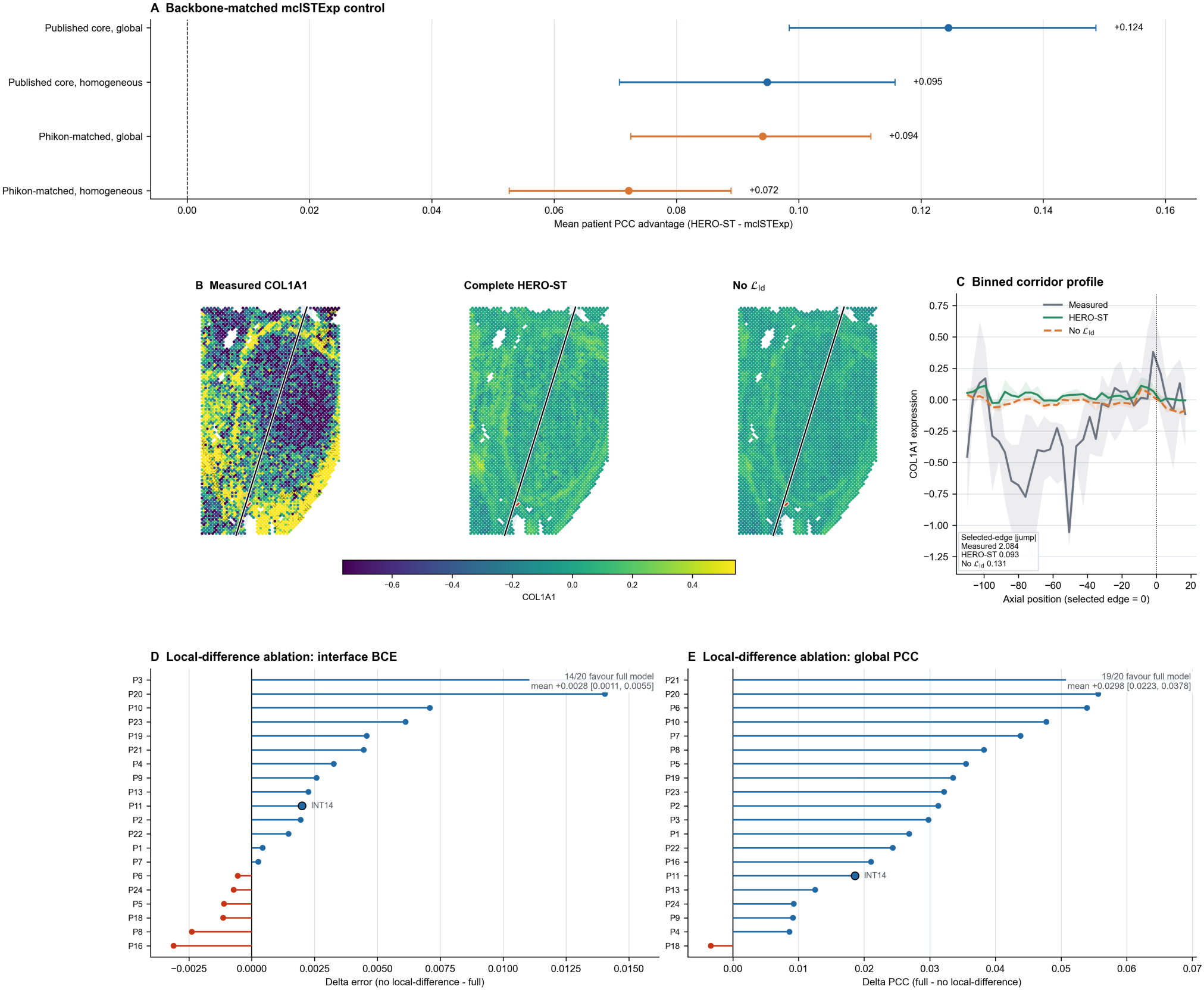
Alternative-explanation controls and the local-difference training signal. (A) Patient-level global and homogeneous-region Pearson correlation coefficient (PCC) advantages over the mclSTExp source-faithful reimplementation and its Phikon-v2-matched counterpart. Points are equal-weight patient means and bars are patient-level bias-corrected and accelerated (BCa) 95% confidence intervals (CIs). (B) Measured COL1A1, complete HERO-ST, and the protocol-matched *λ*_ld_ = 0 ablation on test section INT14 (Patient 11). Independent molecular-interface edges are overlaid on the measured map. The translucent band marks the measured-expression-defined corridor, the black line its centre axis, and the red segment the independent interface edge in that corridor with the largest measured COL1A1 jump. (C) Binned corridor profiles: lines show within-bin medians and ribbons show interquartile ranges; axial position is centred on the selected edge (dotted line), and the absolute expression jumps at its two endpoints are reported descriptively. (D–E) Patient-level paired effects after removing the local-difference objective, following seed averaging within sections and section averaging within patients. Positive interface BCE effects indicate greater error without *ℒ*_ld_; positive global PCC effects indicate higher correlation in the complete model. The complete model was favoured in 14 of 20 patients for interface BCE and 19 of 20 for global PCC; Patient 11 is outlined. Table 2 places this ablation alongside the thirteen new component variants.

We therefore compared thirteen component variants with the frozen confirmatory configuration under matched splits, targets, seeds, and optimization. The variants altered propagation or training signals, including a directly supervised teacher sensitivity test. Patient-level interface BCE and global PCC effects are reported in Table 2; the interface-minus-interior BCE effects are in Supplementary Table S6. Exact patient-level sign-flip tests were Holm-adjusted within each metric for these thirteen variants. The previously reported local-difference ablation was analysed separately without this adjustment.

**Table 2.** Component ablations on Kidney (five seeds, 20 held-out patients): thirteen new variants plus the prior local-difference ablation. Effects are variant minus complete for interface boundary contrast error (BCE) and complete minus variant for global Pearson correlation coefficient (PCC); positive means the variant is worse. Brackets give patient-level bias-corrected and accelerated (BCa) 95% intervals. Exact two-sided sign-flip *p* values are Holm-adjusted within each evaluation metric across the thirteen new variants; the prior ablation is separate. Supplementary Table S6 reports interface-minus-interior and learned-score diagnostics for the new variants.

|  |  | Interface BCE |  | Global PCC |  |
| Group | Variant | Effect [BCa 95%] | Holm *p* | Effect [BCa 95%] | Holm *p* |
|---|---|---|---|---|---|
| Propagator | No edge weighter (uniform weights) | +0.00097 [−0.00038, 0.00276] | 1 | +0.00233 [−0.00253, 0.00792] | 1 |
| Propagator | No destination gate | +0.00006 [−0.00121, 0.00175] | 1 | +0.00268 [−0.00279, 0.00850] | 1 |
| Propagator | No edge weighter or gate | −0.00006 [−0.00107, 0.00128] | 1 | −0.00247 [−0.00928, 0.00381] | 1 |
| Propagator | Uniform GCN with all five losses | −0.00159 [−0.00334, 0.00099] | 1 | −0.00082 [−0.00826, 0.00563] | 1 |
| Gate side | Source-side gate | −0.00066 [−0.00164, 0.00015] | 1 | −0.00561 [−0.01088, 0.00006] | 0.59 |
| Gate side | Symmetric gate | +0.00108 [−0.00030, 0.00268] | 1 | −0.00157 [−0.00677, 0.00424] | 1 |
| Gate side | Penalties on both endpoints | +0.00047 [−0.00066, 0.00211] | 1 | +0.00259 [−0.00303, 0.00917] | 1 |
| Training signal | Teacher off (ℒ<sub>cons</sub> and ℒ<sub>nce</sub> removed) | +0.00388 [0.00236, 0.00581] | 0.002 | +0.03659 [0.02502, 0.04963] | 5 × 10<sup>−5</sup> |
| Training signal | ℒ<sub>cons</sub> off | +0.00426 [0.00181, 0.00662] | 0.034 | +0.00001 [−0.00458, 0.00487] | 1 |
| Training signal | ℒ<sub>nce</sub> off | +0.00082 [−0.00103, 0.00364] | 1 | +0.03538 [0.02601, 0.04804] | 7 × 10<sup>−5</sup> |
| Training signal | ℒ<sub>hn</sub> off | +0.00422 [0.00213, 0.00615] | 0.010 | −0.00345 [−0.01183, 0.00572] | 1 |
| Training signal | Random instead of structure-aware negatives | +0.00165 [0.00038, 0.00295] | 0.22 | −0.00902 [−0.01496, −0.00336] | 0.084 |
| Training signal | ℒ<sub>ld</sub> off<sup>†</sup> | +0.00284 [0.00114, 0.00548] | 0.009 | +0.02980 [0.02234, 0.03777] | 4 × 10<sup>−6</sup> |
| Sensitivity | Teacher supervised against **y** | +0.00406 [0.00229, 0.00622] | 0.005 | +0.01317 [0.00570, 0.02140] | 0.050 |

<sup>†</sup>Originally submitted single-factor ablation (Supplementary Table S1), run separately; its *p* values are unadjusted.

Changing the propagation components produced no statistically detectable differences in interface BCE or global PCC: removing edge weighting changed BCE by +0.00097, removing the destination gate by +0.00006, and replacing the propagator with a uniform GCN trained with all five losses by −0.00159. Jointly removing edge weighting and gating, changing gate placement, and applying penalties at both endpoints likewise produced no significant differences (Table 2). These null tests do not establish equivalence of the propagation architectures.

Training-objective ablations showed clearer effects. Removing *ℒ*_cons_ or *ℒ*_hn_ increased interface BCE by +0.00426 (Holm *p* = 0.034) and +0.00422 (Holm *p* = 0.010), respectively, without a detectable change in global PCC. Disabling the teacher branch by removing both *ℒ*_cons_ and *ℒ*_nce_ increased interface BCE by +0.00388 (Holm *p* = 0.002) and reduced global PCC by 0.03659 (Holm *p <* 10^−4^). Removing *ℒ*_nce_ alone reduced global PCC by 0.03538 but did not significantly change interface BCE. Replacing structure-aware with random negatives did not yield a significant difference after adjustment; direct supervision of the teacher mean increased interface BCE by +0.00406 (Holm *p* = 0.005) (Table 2).

The separately analysed *ℒ*_ld_ ablation also worsened both metrics: interface BCE rose from 1.00295 to 1.00579 (unadjusted exact paired *p* = 0.00911), while global PCC fell from 0.11905 to 0.08925 (unadjusted *p* = 3.81 *×* 10^−6^). The complete model was favoured in 14 of 20 patients on interface BCE and 19 of 20 on global PCC. A COL1A1 corridor on INT14 illustrates one independently selected interface (Table 2; Fig. 4B–E; Supplementary Table S1). The HER2 strong-smoothing control separately illustrates loss of predicted boundary contrast (Supplementary Figure S3).

Across the thirteen new variants, none significantly changed the interface-minus-interior BCE difference after Holm adjustment (Supplementary Table S6). The BCE effects of removing consistency or hard-negative contrast, and the separately analysed local-difference ablation, support contributions from these training objectives within the tested configuration. The propagation-component comparisons did not detect an independent benefit from edge weighting or gating; replacing structure-aware hard negatives with random negatives also did not yield a significant difference after adjustment. These tests do not isolate a particular route by which morphology influences the predictions or establish that gains are concentrated at interfaces. The learned-score diagnostics further limit mechanistic interpretation: the attenuation score does not reliably identify interfaces, and the teacher mean is not a validated expression predictor (Supplementary Note S9).

### Gene-level performance and spatial-domain agreement

The ablations identified contributions from training objectives within the tested configuration. We next examined whether the Kidney PCC advantage over protocol DeepSpot extended beyond selected markers and whether predictions agreed with pathology domains in the separate HER2 cohort. For the 312 genes shared by all five training-selected panels, the equal-weight patient mean of the within-patient median gene-level PCC effect was +0.084 (BCa 95% CI 0.062–0.110). On average, 77.5% of analysable genes per patient had a positive effect (BCa 95% CI 70.7–82.7%), and 19 of 20 patients had a positive median effect (Fig. 5A–B; Supplementary Figure S6; Supplementary Note S8). These are patient-level summaries of a secondary analysis; genes were not treated as independent replicates.

**Figure 5.**
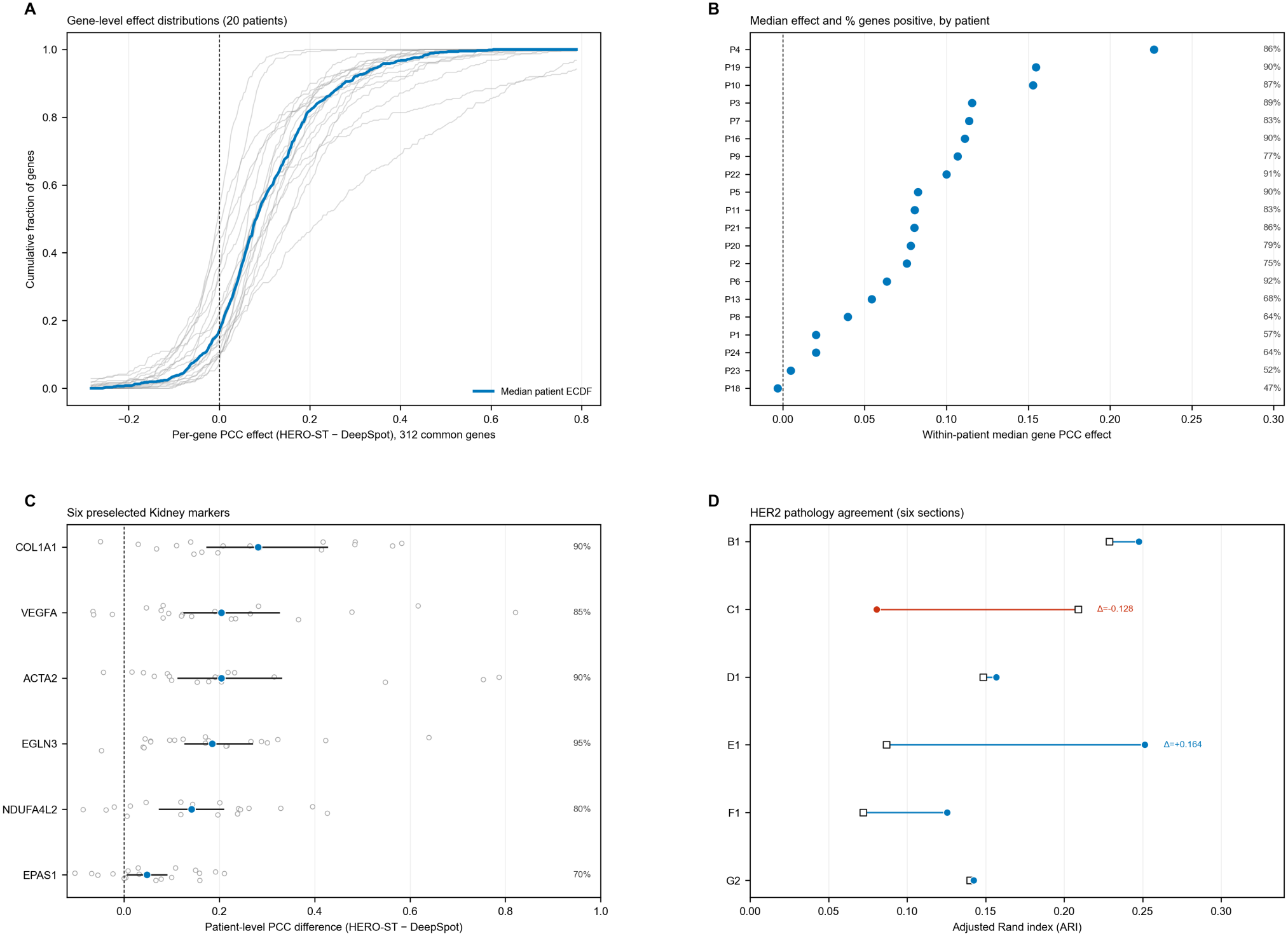
Gene-level Pearson correlation coefficient (PCC) distribution, marker-gene PCC, and HER2 pathology-domain agreement measured by adjusted Rand index (ARI). (A) Patient-specific empirical cumulative distributions (grey) and their pointwise median (blue) of HERO-ST-minus-DeepSpot gene-level PCC effects over the 312-gene cross-seed panel. (B) Within-patient median per-gene effect for each patient; right-side labels give the percentage of the 312 genes with a positive effect. (C) Patient-level PCC differences for six preselected Kidney markers versus DeepSpot. Open circles show individual patients; blue points are equal-weight patient means and horizontal lines are patient-level bias-corrected and accelerated (BCa) 95% confidence intervals (CIs). Right-side labels report the percentage of patients with a positive effect (*n* = 20). (D) Section-level HER2 pathology agreement for HERO-ST and ST-Net on the six comparator-aligned sections; squares and circles show paired adjusted Rand index (ARI) values, with blue and red segments indicating sections favouring HERO-ST or ST-Net.

The six preselected markers illustrate this gene-level pattern. They were chosen before scoring from genes present in every training-selected panel on the basis of established ccRCC compartment associations: VEGFA, EGLN3, NDUFA4L2, and EPAS1 for the hypoxia/HIF tumour programme, and ACTA2 and COL1A1 for stromal and vascular compartments. CA9 was excluded because it was absent from all five panels. Marker effects ranged from +0.0481 for EPAS1 to +0.2815 for COL1A1, spanning the 21st to 98th percentiles of the common-panel distribution (Fig. 5A,C; Supplementary Table S2). The markers thus show examples within the wider distribution, while the patient-level summaries provide the broader comparison.

We next evaluated HER2 spatial-domain agreement against spot-level pathologist annotations (Supplementary Notes S4 and S7). Across six comparator-aligned sections, HERO-ST had the highest mean ARI and NMI among four prediction methods: 0.1674/0.2261 versus 0.1475/0.1938 for ST-Net, 0.1232/0.1667 for HisToGene, and 0.0010/0.0421 for BLEEP (Supplementary Table S3). Figure 5D shows the section-level ARI comparison with ST-Net; adding two further sections preserved the ordering of the four methods (Supplementary Table S4). Results varied by section, illustrated by the E1 success and C1 failure cases (Fig. 6A–B). This secondary analysis measures agreement with the supplied pathology labels, not complete recovery of tissue substructure.

**Figure 6.**
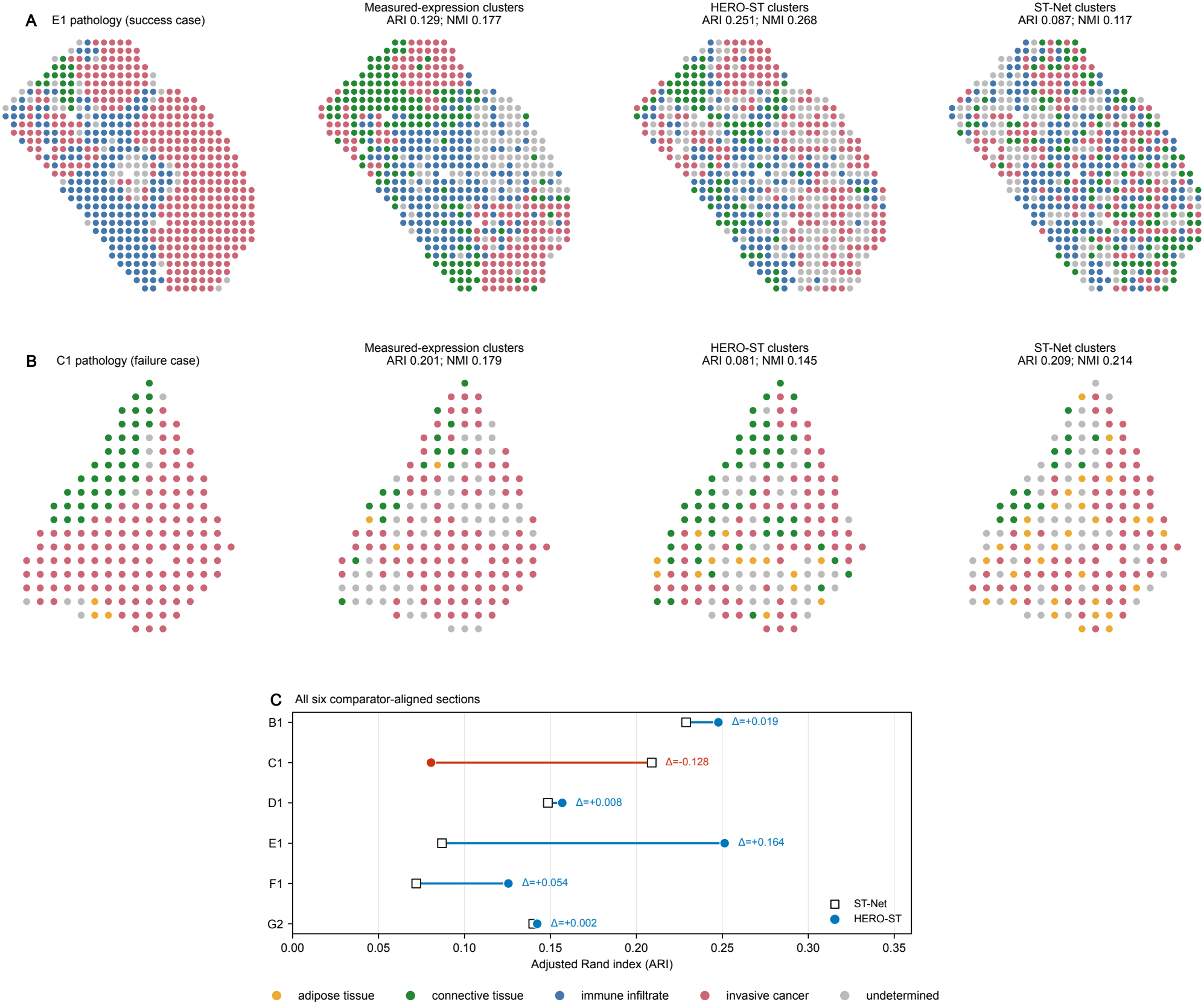
HER2 pathology-domain maps from archived per-spot predictions. (A) E1 was the success case, with the largest HERO-ST-minus-ST-Net adjusted Rand index (ARI). (B) C1 was the failure case. Cluster colours follow pathology labels by maximum-overlap matching; NMI denotes normalised mutual information and both metrics were calculated from the original k-means assignments. (C) Paired ARI for every comparator-aligned section.

Separate literature-method comparisons met the pre-specified criteria on HER2 against ST-Net, HisToGene, and BLEEP, and on Brain against Hist2ST, TRIPLEX, and ST-Net (Supplementary Note S6; Supplementary Figure S4). These cross-cohort comparisons complement the HER2 pathology-domain analysis; the Brain comparison does not evaluate pathology-domain agreement.

## Discussion

Neighbourhood aggregation can attenuate molecular transitions at tissue interfaces, motivating evaluation of local error alongside global predictive accuracy. On the held-out Kidney patients, HERO-ST had lower interface BCE than protocol DeepSpot, ResSAT, DANet, and HECLIP, while its global PCC exceeded that of protocol DeepSpot. Matching DeepSpot’s backbone and training budget reduced but did not eliminate HERO-ST’s interface BCE advantage; matched DeepSpot, however, had higher global PCC. The two metrics thus reveal a comparator-dependent trade-off that would be obscured by either metric alone.

The component ablations help narrow the interpretation of this interface BCE advantage. Removing consistency or hard-negative contrast increased interface BCE, removing InfoNCE reduced global PCC, and the separately analysed local-difference ablation worsened both metrics. By contrast, removing edge weighting or gating, or replacing propagation with a uniform GCN retaining all five losses, produced no detectable difference in interface BCE or global PCC after adjustment. These tests support contributions from training objectives in the tested configuration, without establishing an independent architectural benefit or equivalence of the propagators. The teacher mean did not predict expression accurately; its measured benefit is consistent with an expression-conditioned regularizing role, not verified distillation from an accurate teacher.

The secondary analyses extend the evaluation beyond aggregate Kidney PCC and interface BCE. Across 312 shared genes, an average of 77.5% of analysable genes per patient had positive PCC effects relative to protocol DeepSpot; the six preselected markers span the wider distribution rather than defining it (Fig. 5A–C). On six HER2 sections, predicted-expression clusters from HERO-ST had the highest mean agreement with pathologist labels among the evaluated prediction methods (Supplementary Table S3; Fig. 5D). The small annotated cohort and section-level variation limit the scope of that pathology-domain result.

Interface BCE and global PCC should be considered together, but lower BCE does not imply that measured jumps have been restored. HERO-ST’s mean Kidney interface BCE remained above the zero-jump reference, and its predicted jump mass was small relative to measured jump mass. Against protocol DeepSpot, direction cosine improved and an amplitude-matched BCE gap remained; against matched DeepSpot, neither a directional advantage nor a residual gap after amplitude matching was detected. These post hoc diagnostics describe the comparisons without causally separating direction from amplitude (Table 1; Supplementary Note S9).

The primary Kidney interfaces were defined from measured expression using train-fitted PCA thresholds; held-out-gene and pathologist-annotation interfaces provide complementary checks, but the latter come from a small, separate HER2 cohort. The interface-versus-interior and contrast-stratified analyses do not establish that gains concentrate at boundaries. Further work should test whether the relative BCE advantage extends to larger, independently annotated cohorts and improve recovery of measured jump amplitudes.

Taken together, the patient-disjoint comparisons support lower relative interface error under the tested protocols, with a global-correlation trade-off against matched DeepSpot. The ablations implicate several training objectives within HERO-ST’s current configuration, while leaving the independent role of selective propagation unresolved.

## Conclusion

HERO-ST combines frozen histopathology features, residual graph propagation, and multiple training objectives for spatial gene expression prediction from H&E histology. On held-out Kidney patients, it reduced interface BCE relative to protocol DeepSpot, ResSAT, DANet, and HECLIP. The advantage persisted against backbone- and budget-matched DeepSpot, which achieved higher global PCC. Ablations support contributions from several training objectives but did not detect an independent benefit from edge weighting or destination gating in the tested configuration. Mean interface BCE remained above the zero-jump reference, so recovery of measured expression jumps remains limited. These results support joint reporting of interface error and global accuracy while motivating stronger validation and improved absolute recovery of tissue-interface contrast.

**Key Points**

- HERO-ST predicts spot-level spatial gene expression from H&E histology using deep image features, residual graph propagation, and complementary training objectives.
- On held-out Kidney patients, HERO-ST has lower interface BCE than protocol DeepSpot, ResSAT, DANet, and HECLIP. Its interface advantage persists against backbone- and budget-matched DeepSpot, with a modest global-PCC difference favouring that comparator.
- Across 312 common Kidney genes, an average of 77.5% of analysable genes per patient show positive PCC effects over protocol DeepSpot; component ablations support contributions from the training objectives.
- In a secondary analysis of six HER2 sections, HERO-ST has the highest mean pathology-domain agreement among the evaluated prediction methods. The results support assessing interface fidelity alongside global accuracy.

## Availability of source code and requirements

Source code, configuration files, and paper-facing analysis records are available at https://github.com/chenxofhit/HeroST. Raw HEST data, access tokens, and foundation-model weights are not redistributed and must be obtained from the original providers.

## Data availability

Paired histology and spatial-transcriptomics data were obtained from the gated `MahmoodLab/hest` repository on Hugging Face after acceptance of the provider’s access terms. Frozen cohort identifiers are distributed with the code. Users must obtain source data directly from HEST-1k and comply with its current licence and access conditions. Paper-facing aggregate metrics and patient-level difference tables contain no raw molecular measurements.

## Ethics statement

This study is a secondary computational analysis of de-identified data obtained from HEST-1k under provider-controlled access conditions. No participants were recruited and no new human specimens were collected. Ethical approvals and consent procedures are those reported by the original studies and HEST-1k.

## Author contributions

Conceptualization: Xiang Chen. Investigation: Xiang Chen, Xiaoyu Liu, Zhiyi Xie. Methodology: Xiang Chen. Project administration: Xiang Chen. Resources: Xiang Chen. Software: Xiang Chen. Supervision: Min Li, Xiang Chen. Writing – original draft: Xiang Chen. Writing – review & editing: Xiang Chen, Xiaoyu Liu, Zhiyi Xie, Min Li.

Conflict of interest: The authors declare no competing interests.

## Funding

This work was supported by the National Natural Science Foundation of China under Grants (No.62202162).

## Acknowledgements

We thank the anonymous reviewers for their constructive comments and suggestions, which helped improve the manuscript.

## Supplementary data

Supplementary Notes S1–S9, Tables S1–S10, and Figures S1– S10 provide leakage controls, architecture and loss details, baseline departures and matched comparisons, metric definitions, component ablations and gradient flow, learned-score and interface diagnostics, marker and gene-level results, additional-cohort analyses, and representative spatial examples.

## Author biographies

**Xiang Chen** is an Associate Professor at the School of Computer Science and Engineering, Hunan University of Science and Technology, China. His research focuses on machine learning for computational pathology and spatial omics.

**Xiaoyu Liu** is a postgraduate student at the School of Computer Science and Engineering, Hunan University of Science and Technology, China. Her research focuses on deep learning approaches for spatial transcriptomics analysis.

**Zhiyi Xie** is a postgraduate student at the School of Computer Science and Engineering, Hunan University of Science and Technology, China.

**Min Li** is a Professor at the School of Computer Science and Engineering, Central South University, China. Her research interests include bioinformatics and systems biology.

## Supplementary Materials

## Supplementary Notes

### S1 Cohorts, preprocessing, and leakage controls

The main-text Methods subsection “Dataset description and data preprocessing” describes the Kidney, HER2, and Brain EPM cohorts and the shared preprocessing. The primary Kidney clear-cell renal-cell carcinoma (ccRCC) sections and the Brain EPM Visium sections were taken from HEST-1k [Jaume et al., 2024]. Complementary HER2 and Brain analyses used the same HERO-ST configuration as the primary Kidney evaluation.

Spot-level HER2 pathology labels were obtained from the Andersson HER2-positive breast-cancer study archive [Andersson et al., 2021] (Zenodo record 4751624). Eight annotated sections mapped to HEST as follows: A1/SPA154, B1/SPA148, C1/SPA142, D1/SPA136, E1/SPA130, F1/SPA127, G2/SPA123, and H1/SPA121. Rounded pathology-label coordinates matched HEST array coordinates exactly for every retained spot.

Patient and slide identifiers were checked for disjointness before model construction; no spot from a slide could be split across folds. For each Kidney seed, the 24 patients (one section each) were divided into 12 training, six validation, and six test patients; the union of the five test sets contained 20 patients.

The protocol was formally amended from an initial 24-section/20-patient assumption after source metadata established that all 24 Kidney sections belonged to distinct patients. The frozen original record was retained, and the timestamped amendment specified “24 sections, 24 patients; the five fixed-seed test union covers 20 patients.” This change corrected the biological-unit description without changing seeds, predictions, or outcomes.

### S2 Architecture, losses, and optimization

Phikon-v2 supplied a frozen 1,024-dimensional class-token representation [Filiot et al., 2024]. A trainable linear layer projected it to 256 dimensions. Two lightweight heads produce the propagation-attenuation score *b*_*i*_ (termed “boundaryness” in the development code) and the complexity score *c*_*i*_. During development these heads could be supervised by image-derived proxies (a local image-disagreement score from pooled patch representations and the six spatial neighbours, and mean absolute horizontal and vertical image gradients), but in the frozen confirmatory configuration the proxy loss weight is zero, so *b*_*i*_ and *c*_*i*_ are trained only through the task losses. The submitted version of this note incorrectly stated that the proxies were used; the correction does not change any reported number because the confirmatory checkpoints never used them. Neither score uses expression or domain annotations; Supplementary Note S9 evaluates whether the learned *b*_*i*_ tracks molecular interfaces.

The graph had six coordinate neighbours per spot. Four learned non-negative scalar terms weighted spatial proximity, morphology similarity, destination attenuation score, and destination complexity. After source-wise softmax normalization, messages were accumulated at the destination and multiplied by a monotone attenuation-dependent gate. Two propagation layers were used.

The losses in the main-text Methods subsection “Privileged expression teacher and training objective” used weights 1.0 (heteroscedastic, implicit [Kendall and Gal, 2017]), 1.0 (consistency), 0.5 (InfoNCE), 1.0 (hard-negative contrast), and 4.0 (local-difference). The three additional losses explicitly assigned zero weight in the frozen configuration were confidence calibration (`w_m3_calibration` ), spatial variance recovery (`w_m4_variance_recovery` ), and image-proxy supervision of *b*_*i*_ and *c*_*i*_ (`w_m1_aux` ); the selection was recorded before the confirmatory runs. The training code also supports direct teacher-mean supervision and an embedding spatial-decorrelation penalty, both disabled by default and absent from the frozen objective; teacher supervision was enabled only in the subsequent sensitivity variant. Table S10 lists, for each of the five active losses, which modules receive gradient; in particular the teacher cross-attention and fusion modules receive no gradient from any active loss and remain at their random initialization. The expression encoder is a two-layer MLP (512 → 256 → 256) with a ReLU between its linear layers; InfoNCE trains this encoder and the image pathway, with temperature 0.1. Hard negatives used structure-aware edges at or above the 0.70 quantiles for pair attenuation score and true expression-difference norm, with margin 1.0. The local-difference loss used every directed edge of the training spatial graph, weighted by 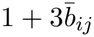 it did not select an interface subset. The privileged teacher was applied to all training spots.

Models were trained for 30 epochs with Adam, learning rate 10^−3^, weight decay 10^−5^, and one whole-slide graph per batch. Large-slide patches were streamed in chunks through the frozen backbone. Seeds 0–4 were fixed for all pre-specified comparison groups reported here.

HERO-ST has 305,085,387 total parameters, of which 1,733,579 are trainable and 303,351,808 are frozen, and its checkpoint occupies 1.221 GB (10^9^ bytes per GB). On the experiment host, the five training runs took a mean of 221.5 s (range 196.3–253.6 s). For representative Kidney section INT6 (1,667 spots) on one RTX 3090, uncached inference, including frozen Phikon-v2 feature extraction, took 12.786 s with 3.297 GB peak allocated GPU memory; exact-feature cached inference took 0.0094 s with 1.295 GB and is not an end-to-end deployment time.

### S3 Baseline implementations

The Kidney comparison set was chosen for both competitive performance and distinct uses of spatial context. The patch-only model and a uniform graph convolutional network (GCN) provide internal controls. Every method below used the same patient splits, training-only panel of 512 highly variable genes (HVGs), normalization, and equal-weight patient aggregation. Source-faithful cores retained each method’s defining computation under that shared protocol, so the values are direct comparisons within this study rather than reproductions of published benchmark tables.

| **Method** | **Role here** | **Implementation** |
|---|---|---|
| **DeepSpot** [Nonchev et al., 2025] | Explicit subspot and neighbourhood context. | Official spot-level core. Frozen Inception-v3 on the centre spot, nine subspots, and the neighbour bag; Phi/Rho network, 10 ensemble members, 512-d, dropout 0.3, MSE, 10 epochs, AdamW. |
| **mclSTExp** [Min et al., 2024] | Contrastive image–expression learning and retrieval; also the backbone-match control. | Source-faithful core. DenseNet121, two-layer PreNorm attention (eight 64-d heads), coordinate embeddings, 256-d projections, temperature 1, 90 epochs, top-200 cosine retrieval with inverse-square L2 aggregation. The matched variant replaces only DenseNet121 with the frozen Phikon-v2 class token. |
| **ResSAT; DANet** [Liu et al., 2026, Wu et al., 2025] | Pre-specified competitive pair. | Official-code implementations in isolated environments. ResSAT: 100 epochs, patience 10. DANet: DenseNet121, 25 epochs, batch 256. |
| **HECLIP** [Wang et al., 2025] | Image–expression alignment. | Official-code implementation. ResNet50, 15 epochs, batch 128, top-50 retrieval. |
| **TRIPLEX** [Chung et al., 2024] | Target, neighbour, and whole-slide views (Kidney primary evaluation). | Official-code implementation. Live 224 × 224 target patches through the upstream model (GSE240429 Visium config). Neighbour and global views from pinned UNI-v1 [Chen et al., 2024] (5 × 5 neighbour tokens of dimension 1024), not the paper's Ciga-pretrained ResNet18 extractors. AdamW, 200-epoch cap, validation-loss early stopping (patience 10). |
| **Patch-only; uniform GCN** | Ordinary spatial context without HERO-ST's selective propagation. | Shared frozen Phikon-v2 features. |
| **ST-Net; HisToGene; BLEEP; Hist2ST; controlled TRIPLEX** [He et al., 2020, Pang et al., 2021, Xie et al., 2023, Zeng et al., 2022] | Complementary HER2 and Brain literature comparisons. | Architecture-family reimplementations under the shared protocol. Controlled TRIPLEX uses ImageNet ResNet18 with graph-pooled neighbour and attention-pooled slide views (50 epochs); it is not the Kidney UNI three-view implementation. Not official reproductions. |

The shared outer protocol makes the methods directly comparable here but differs from their original benchmark settings. Table S7 lists, for each Kidney baseline, the published configuration, the configuration used here, and the reason for every departure. The most consequential departure is DeepSpot’s encoder and budget: the published DeepSpot uses pathology foundation-model features (UNI, Phikon, or H-optimus-0 depending on the dataset) with early stopping and nested hyper-parameter selection, whereas the protocol DeepSpot here used frozen Inception-v3 features and 10 epochs. Because this could inflate HERO-ST’s advantage, DeepSpot was retrained with the same frozen Phikon-v2 features as HERO-ST for 10 and 30 epochs and with Inception-v3 for 30 epochs, under the same splits, targets, and seeds (Table S8). The matched runs were added after submission and were not part of the pre-specified comparison family; they are reported descriptively with Holm adjustment across the three new variants within each evaluation metric. Against the backbone- and budget-matched DeepSpot (Phikon-v2, 30 epochs) HERO-ST retained its boundary contrast error (BCE) advantage (+0.01686, 95% bias-corrected and accelerated (BCa) interval 0.01147–0.02378; 20/20 patients) but had lower global Pearson correlation coefficient (PCC) (−0.00909, 95% BCa −0.01744 to −0.00132; Holm *p* = 0.046), so global-PCC non-inferiority within the 0.01 margin was not established against that comparator.

The reported Holm *p* = 0.046 tests the unshifted PCC difference; it is not a margin-adjusted non-inferiority test, and the point difference alone cannot establish non-inferiority. Matching only the budget (Inception-v3, 30 epochs) worsened DeepSpot’s interface BCE (1.0422) while partly closing the global-PCC gap (0.0627).

### S4 Metrics and statistical procedure

This note is the canonical definition of the reported evaluation quantities. The main Methods state only their roles in the decision rule.

#### Independent molecular interfaces

A 16-component expression principal component analysis (PCA) basis and edge-contrast thresholds were fitted on training sections only, after the same training-only normalization used for the prediction targets. Let **z**_*i*_ ∈ ℝ^*K*^ be the projection of spot *i* onto this frozen basis (*K* = 16). On each section, unique undirected adjacent-spot edges *e* = (*i, j*) received the root-mean-square PCA contrast

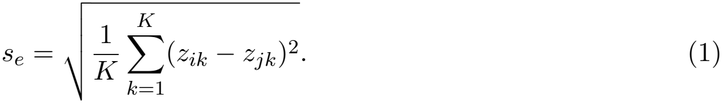

Edges with *s*_*e*_ above the frozen 0.95 training quantile formed the interface set *I*; edges below the 0.50 quantile formed the interior reference. Thresholds were never refit on test sections, and evaluation interfaces were not taken from the HERO-ST attenuation score. For *e* = (*i, j*), the measured and predicted gene-wise jumps are 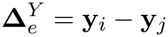 and 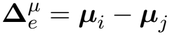.

#### Boundary contrast error

The primary Kidney local metric is

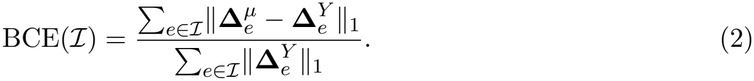

Lower BCE indicates smaller interface-jump error. A predictor with zero jump on every evaluated edge has BCE exactly 1. The same statistic on interior edges is the interior reference used in the interface-versus-interior comparisons.

#### Direction cosine and jump retention

These quantities split interface error into directional agreement and recovered amplitude; they are descriptive and are not part of the primary Kidney decision rule. Jump retention is the ratio of total predicted to total measured *L*_1_ jump mass,

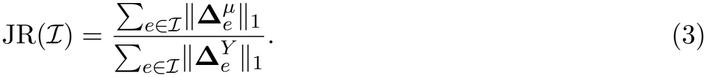

Per-edge direction cosine uses the *L*_2_ inner product in gene space,

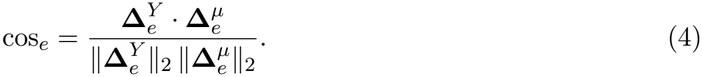

The reported direction cosine is the measured-jump-norm-weighted mean over edges with both jumps of positive *L*_2_ length (*I*^*′*^),

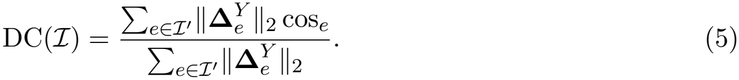

#### Pearson correlation coefficient

For gene *g*, let *r*_*g*_ be the correlation of 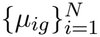 with 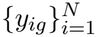 across spots in a section,

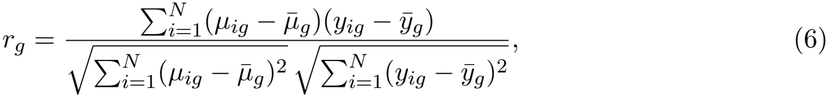

undefined when either vector is degenerate. Global PCC is the arithmetic mean of the finite *r*_*g*_ values,

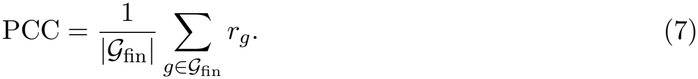

Homogeneous-region and other zone-stratified PCC values use the same mean per-gene statistic restricted to the spots in that region. Marker-gene analyses report the same *r*_*g*_ for each preselected gene, then follow the patient-level aggregation below.

#### Mean absolute error (MAE)

Global MAE is the mean absolute deviation on the same normalized targets,

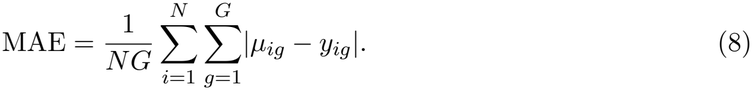

MAE is a secondary absolute-error check.

#### Adjusted Rand index (ARI) and normalised mutual information (NMI)

HER2 spatial-domain scores compare k-means clusters of predicted expression with pathologist labels. Training-normalized predictions were reduced by PCA to at most 32 components and clustered section-wise by k-means (`n_init=100`, `random_state=0` ), with the cluster count set to the number of pathology labels on that section. Let *n*_*uv*_ be the number of spots assigned to predicted cluster *u* and pathology label *v*, with row totals *n*_*u·*_, column totals *n*_*·v*_, and *n* spots. ARI is the Hubert–Arabie chance-corrected pair agreement

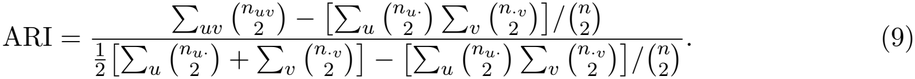

With cluster entropy *H*(*U* ), label entropy *H*(*V* ), and mutual information *I*(*U, V*),

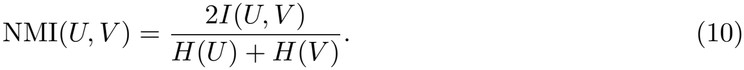

ARI and NMI used equal section weights. The six-section comparator-aligned set was fixed as B1, C1, D1, E1, F1, and G2; the eight-section sensitivity set additionally included A1 and H1. Each section used one fixed patient-held-out seed; D1 used seed-0 validation because no fixed seed placed it in the test fold, and it was not used for fitting, early stopping, or analysis selection.

#### Analysis units and aggregation hierarchy

Spot-level metrics were computed within sections before higher-level aggregation; no spot from a section entered both training and test folds. Primary Kidney effects were calculated as paired metric differences for each seed and section, averaged over seeds within section and sections within patient, then averaged with equal weight over the 20 held-out patients. Predictions were not averaged across seeds before scoring; each section contributed only its held-out evaluations. Secondary HER2 pathology-domain analyses treated each annotated section as one unit and used equal section weights. Seeds, sections, spots, and genes were not treated as independent biological replicates, and cohorts were not pooled for primary tests. Exact sign-flip tests used patient effects, and patient-resampled BCa 95% intervals summarized uncertainty. Decisions followed the exact tests rather than interval exclusion of zero.

#### Multiplicity and secondary analyses

Holm correction was applied only within comparison groups fixed before each primary evaluation. The DeepSpot comparison required both lower interface BCE and global PCC within the pre-specified fixed margin. The ResSAT/DANet comparison group contained four one-sided tests; the interface-versus-interior comparison group contained seven interface-minus-interior effects; the HER2 and Brain literature comparison groups used Bonferroni correction across six boundary/transition tests.

The local-difference ablation changed only *λ*_ld_ to zero and used paired exact patient tests with BCa intervals. The six Kidney markers were selected after the HVG-coverage check and before scoring; their raw paired *p*-values were archived but not promoted to primary claims.

### S5 Kidney mechanism ablation and marker-gene analysis

The mechanism table combines the complete HERO-ST model, the frozen Phikon-v2 uniform-GCN control, and a newly trained single-factor ablation with *λ*_ld_ = 0. All rows used the same patient-disjoint splits, training-selected 512-HVG panel, five seeds, normalization, and equal-weight patient aggregation.

Relative to the complete model, removing *L*_ld_ increased interface BCE by 0.00284 (95% CI 0.00114–0.00548) (exact paired two-sided *p* = 0.00911) and reduced global PCC by 0.02980 (95% CI 0.02234–0.03777) (*p* = 3.81 *×* 10^−6^). The ablation is secondary mechanism evidence and was not added to the primary Kidney baseline comparison group.

#### Component ablation

After submission, thirteen new component variants of the frozen confirmatory configuration were trained under identical splits, 512-HVG targets, five seeds, 30 epochs, and optimizer settings, and compared with the complete model on interface BCE, global PCC, and the interface-minus-interior BCE difference (Table S6). The variants were: uniform edge weights (no edge weighter), no destination gate, both the edge weighter and destination gate removed (residual uniform propagation), a uniform GCN propagator trained with all five losses, source-side gate, symmetric gate, destination penalties applied to both endpoints, teacher disabled (removing both *ℒ*_cons_ and *ℒ*_nce_), *ℒ*_cons_ removed, *ℒ*_nce_ removed, *ℒ*_hn_ removed, random instead of structure-aware negatives, and a sensitivity variant in which the teacher is additionally supervised against measured expression. The previously reported *ℒ*_ld_ ablation (Table S1) remained separate and was not included in the thirteen-variant Holm family. Positive effects indicate deterioration in interface BCE or global PCC, or an increased interface-minus-interior BCE difference; *p* values are exact two-sided patient-level sign-flip tests, Holm-adjusted within each evaluation metric across the thirteen new variants. No propagator or gate-side variant showed a detectable difference on interface BCE or global PCC (all Holm *p* ≥ 0.59 for those two metrics), whereas removing *ℒ*_cons_, *ℒ*_hn_, or the teacher increased interface BCE (Holm *p* = 0.034, 0.010, and 0.002) and removing the teacher or *ℒ*_nce_ reduced global PCC by about 0.036 (Holm *p <* 10^−4^). Supervising the teacher numerically worsened both metrics; the global-PCC Holm *p* = 0.050 is at the reported rounding boundary. No variant’s interface-minus-interior change was significant after Holm adjustment; for example, removing the destination gate gave Holm *p* = 0.26 on this metric. The uniform GCN trained with all five losses had no detectable difference from the complete model. These results support contributions from the training signals and do not establish an independent benefit from the morphology-conditioned propagator; the null tests do not establish equivalence of architectures.

Six Kidney markers were selected before scoring from genes present in every seed-specific 512-HVG panel. CA9 was excluded because it was absent from all five panels. Table S2 gives equal-weight patient mean PCC and BCa bootstrap intervals for the HERO-ST–DeepSpot difference.

The consistently positive differences extend the two Figure 2 maps to all six preselected genes. They remain descriptive secondary results; the table does not define a new primary evaluation group.

### S6 Complementary HER2 and Brain comparisons

HER2 internal controls (seeds 0–4) compared HERO-ST with patch-only regression, uniform graph context, and deliberate strong smoothing under shared Phikon-v2 features. Global mean PCC was 0.138, 0.099, 0.065, and 0.078, respectively. Patient-clustered bootstrap yielded five of six Bonferroni-adjusted boundary/transition tests in HERO-ST’s favour. Homogeneous-region advantages remained positive (+0.033, +0.060, and +0.048).

HER2 literature comparisons against ST-Net, HisToGene, and BLEEP (seeds 0–4, seven patients) gave global mean PCC 0.136 versus 0.051, 0.019, and 0.007. Five of six Bonferroni tests passed. Homogeneous-region secondary checks were +0.077, +0.103, and +0.113.

Brain EPM comparisons against Hist2ST, TRIPLEX, and ST-Net (seeds 0–4) gave global mean PCC 0.086 versus 0.028, 0.054, and 0.063. The pre-specified literature-cohort criteria were met. Four of six Bonferroni tests passed; ST-Net boundary and transition comparisons did not (*p* = 0.052 and 0.098). Homogeneous-region secondary checks were positive against all three baselines.

### S7 HER2 pathology-domain recovery

The primary analysis used the six pathology-annotated sections commonly aligned with the comparator literature. ARI and NMI are defined in Supplementary Note S4. HERO-ST had the highest mean ARI and NMI among the four prediction methods (Table S3). Measured expression was included only as a descriptive reference and was not treated as a competing predictor.

Relative to the strongest competing predictor, ST-Net, HERO-ST increased mean ARI by 0.0198 and mean NMI by 0.0323. Adding A1 and H1 did not change the ordering among prediction methods (Table S4).

This analysis asks whether predicted expression retains pathology-associated spatial domains; it does not show that the clusters recover all biological substructure. Its oracle cluster count, small number of sections, and inclusion of one fixed validation section limit inference. Accordingly, the result is reported as secondary/exploratory and is separate from the primary Kidney baseline evaluation.

The pre-recorded section-level differences were also used to display one success case (E1) and one failure case (C1) in the main text, without changing the six-section analysis. Supplementary Figure S5 retains the full-resolution maps. For display only, independently fitted k-means labels were assigned to pathology-label colours by maximum-overlap Hungarian matching; ARI and NMI were calculated before that assignment and are invariant to cluster numbering.

### S8 Gene-level distributions and absolute-error compatibility

The gene-level distribution analysis rescored the same frozen HERO-ST and DeepSpot checkpoints over the intersection of the five training-selected 512-HVG panels. PCC was computed separately for each gene and slide, followed by seed-within-slide and slide-within-patient aggregation. The plotted empirical distributions, patient median effects, and fractions of genes with positive effects are descriptive. Genes were not treated as independent replicates, and no gene-level hypothesis test was performed. The cross-seed panel intersection contained 312 genes; 310–312 had defined paired PCC effects per patient after constant-vector cases were omitted by the frozen correlation rule. The equal-weight patient mean of the within-patient median gene effect was 0.08396 (patient-level BCa 95% interval 0.06227–0.11012), and the corresponding mean gene effect was 0.10590 (0.08255–0.13405). On average, 0.7750 of analysable genes per patient had a positive effect (0.7069–0.8272); 19 of 20 patients had a positive median gene effect, while Patient 18 had a slightly negative median (−0.00317) and 0.469 of genes positive (Supplementary Figure S6). These patient-level intervals summarize cohort heterogeneity and are not gene-level tests.

As a complementary absolute-error check, the already archived per-slide MAE values were aggregated with the same seed-within-slide and slide-within-patient order. Mean patient MAE was 0.81062 for HERO-ST and 0.80800 for DeepSpot on the shared normalized targets. The oriented effect (DeepSpot minus HERO-ST, so positive favours HERO-ST) was −0.00262 (patient-level BCa 95% interval −0.02731 to 0.01411; exact two-sided sign-flip *p* = 0.816); 13 of 20 patients favoured HERO-ST (Supplementary Figure S7). Thus, the correlation advantage did not translate into a detectable mean absolute-error advantage. This analysis is secondary and was not added to the pre-specified Kidney test family.

### S9 Learned attenuation score, teacher accuracy, and interface decomposition

The diagnostics in this note were computed post hoc from saved predictions and scores. Primary comparisons use frozen confirmatory HERO-ST checkpoints and archived protocol-baseline predictions; analyses of the thirteen component variants and matched DeepSpot runs use predictions from the additional training described in Supplementary Notes S3 and S5. No model was retrained specifically for these post hoc diagnostics.

#### Learned attenuation score

On held-out spots, the Spearman correlation between the learned score *b*_*i*_ and the development image-disagreement proxy was −0.005, so the unsupervised head did not rediscover the proxy. Its area under the receiver operating characteristic curve (AUROC) for separating spots incident to a primary molecular-interface edge from all other spots was 0.41, with mean *b*_*i*_ 0.33 at interface spots versus 0.45 elsewhere, that is, the model attenuated propagation less, not more, at molecular interfaces. The reported gated edge-weight diagnostic was 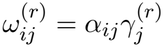, the source-normalized edge weight times the destination gate in layer *r*. For each seed and slide, the mean 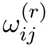 over directed molecular-interface edges was divided by its mean over directed low-contrast interior edges; these ratios were averaged across layers, then seeds within section and sections within patient, with equal patient weights. The resulting interface-to-interior ratio was 1.08. This diagnostic measures edge-weight and gate attenuation; it excludes message-vector norms and is not the norm of a spot’s aggregated message. The complexity score *c*_*i*_ had an interface AUROC of 0.58. The same inverted association of *b*_*i*_ held across the thirteen new variants (interface AUROC 0.416–0.423; Table S6). In the uniform-GCN variant, *b*_*i*_ no longer controls propagation but still weights the local-difference loss and enters hard-negative selection. Hard-negative selection uses 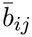 and measured expression differences on training edges; *ℒ*_ld_ uses all training graph edges with 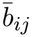-dependent weights. Evaluation interfaces instead use the training-fitted molecular-contrast rule and never use *b*_*i*_; they are independently defined from the model scores, although the primary definition shares the predicted gene panel with the training targets. The held-out-gene and pathologist-annotation checks below address that remaining dependence.

#### Teacher accuracy

The teacher mean ***µ***^t^, computed on held-out slides with measured expression supplied as input, had global PCC −0.013 against measured expression, compared with 0.119 for the image-only prediction. Because the cross-attention and fusion modules receive no gradient (Table S10), the teacher applies randomly initialized, untrained attention and fusion modules to the learned image and expression embeddings, then applies the shared, trained mean head. Its output can change as these embeddings and the shared head train, despite the fixed attention and fusion parameters; *ℒ*_cons_ is therefore best interpreted as an expression-conditioned regularizer, with empirical benefit rather than demonstrated distillation from an accurate teacher. Supervising the teacher directly numerically worsened both metrics (Table S6), with global-PCC Holm *p* = 0.050 at the reported rounding boundary.

**Amplitude versus direction**. For each model, seed, and held-out slide, scale-matched BCE was computed using the scalar that minimizes interface *L*_1_ jump error,

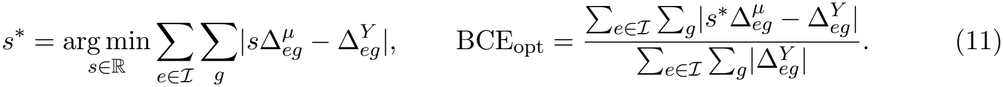

The implementation obtains *s*^*^ as a weighted median of 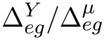, with weights 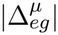, excluding numerically zero predicted jumps. The scalar is unrestricted and can be negative, so this diagnostic can reverse all jump signs as well as change amplitude; it does not match the total measured jump mass or isolate direction alone. Because *s*^*^ is fitted using held-out measured jumps separately for each model, seed, and slide, this is an oracle diagnostic and not a deployable calibration. A separate comparator-to-HERO-ST amplitude diagnostic uses the non-negative factor

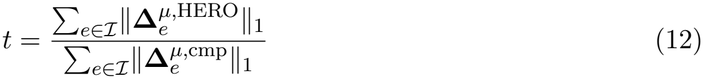

to rescale the comparator jumps before recomputing BCE. Sign agreement is weighted by the magnitude of each measured gene–edge jump,

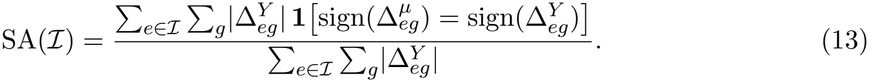

Zero measured jumps have zero weight. Metrics and paired metric differences were computed for each seed and slide before averaging seeds within section, sections within patient, and patients equally; predictions and fitted scalars were not pooled before scoring. Against the protocol DeepSpot, HERO-ST’s raw advantage of +0.0218 reduced to +0.0083 after comparator amplitude matching (exact two-sided *p* = 0.0007), leaving roughly 38% of the raw gap under that diagnostic. This residual is consistent with the separately observed directional advantage, but is not a unique causal partition of amplitude and direction. Against the backbone- and budget-matched DeepSpot the residual was +0.00007 (*p* = 0.92), and direction cosine and weighted sign agreement were numerically in DeepSpot’s favour (main-text Table 1); these null tests do not establish equality.

#### Contrast-stratified effects

All undirected 6-NN edges on held-out slides were assigned to five strata by the train-frozen quantiles of measured-expression PCA edge contrast used to define the primary interfaces (*<* 0.50, 0.50–0.80, 0.80–0.90, 0.90–0.95, and ≥ 0.95). The DeepSpot-minus-HERO-ST BCE effect was +0.0182, +0.0226, +0.0250, +0.0285, and +0.0218 (all Holm *p <* 10^−4^), with a per-stratum linear trend of +0.00131 (*p* = 0.070); against the matched DeepSpot the effects were +0.0224, +0.0226, +0.0215, +0.0190, and +0.0169 (trend −0.00147, *p* = 0.084) (Figure S9).

#### Held-out-gene interfaces

Interfaces were redefined from the first 16 principal components of 512 genes at training-variance ranks 513–1,024, which HERO-ST never predicted, using the same train-frozen 0.95 quantile; their edge set overlapped the primary interfaces with mean Jaccard index 0.48. On these interfaces HERO-ST’s BCE advantage was +0.01864 (95% BCa 0.01423–0.02507; 20/20 patients) over the protocol DeepSpot and +0.01845 over the matched DeepSpot; the interface-minus-interior difference was not significant.

#### Pathologist-annotation interfaces on HER2

On the eight annotated HER2 sections, interface edges were defined as 6-NN pairs whose pathologist labels differ and interior edges as pairs with identical labels; archived per-spot predictions of HERO-ST, ST-Net, HisToGene, and BLEEP were scored on the training-normalized 512-gene panel (Table S9). On the six comparator-aligned sections, HERO-ST had the lowest interface BCE on 6/6 sections against ST-Net and HisToGene and on 3/6 against BLEEP. This analysis is secondary and exploratory; its interfaces are independent of both expression and HERO-ST.

## Supplementary Tables

**Table S1:**
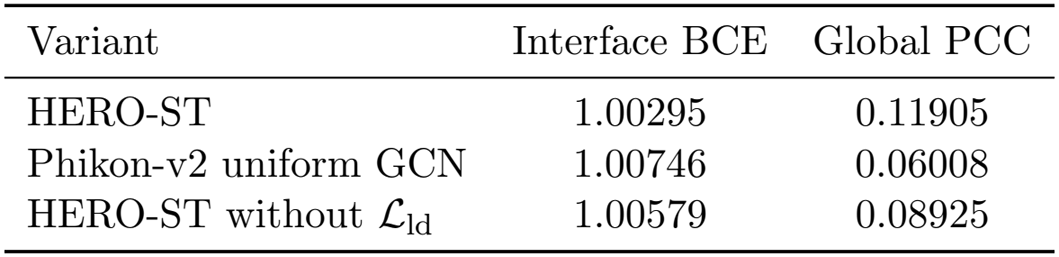
Kidney mechanism controls. Lower interface boundary contrast error (BCE) and higher global Pearson correlation coefficient (PCC) are better. The no-*L*_ld_ row is the newly trained single-factor ablation.

| Variant | Interface BCE | Global PCC |
|---|---|---|
| HERO-ST | 1.00295 | 0.11905 |
| Phikon-v2 uniform GCN | 1.00746 | 0.06008 |
| HERO-ST without ℒ<sub>ld</sub> | 1.00579 | 0.08925 |

**Table S2:** Kidney marker-gene Pearson correlation coefficient (PCC). Bias-corrected and accelerated (BCa) intervals are shown; all differences are HERO-ST minus DeepSpot; *n* = 20 patients.

| Gene | HERO-ST | DeepSpot | Difference [BCa interval] |
|---|---|---|---|
| VEGFA | 0.2494 | 0.0450 | +0.2044 (0.1256, 0.3251) |
| ACTA2 | 0.1682 | −0.0356 | +0.2039 (0.1131, 0.3298) |
| EGLN3 | 0.2332 | 0.0482 | +0.1850 (0.1280, 0.2684) |
| COL1A1 | 0.2384 | −0.0431 | +0.2815 (0.1740, 0.4266) |
| NDUFA4L2 | 0.1102 | −0.0316 | +0.1418 (0.0741, 0.2080) |
| EPAS1 | 0.0558 | 0.0076 | +0.0481 (0.0070, 0.0889) |

**Table S3:** HER2 pathology-domain recovery on the six-section primary set, measured by adjusted Rand index (ARI) and normalised mutual information (NMI). Sections were weighted equally. BCa denotes bias-corrected and accelerated.

| Method | Mean ARI | Mean NMI |
|---|---|---|
| HERO-ST | 0.1674 | 0.2261 |
| ST-Net | 0.1475 | 0.1938 |
| HisToGene | 0.1232 | 0.1667 |
| BLEEP | 0.0010 | 0.0421 |
| Measured expression (reference) | 0.1736 | 0.2094 |

**Table S4:**
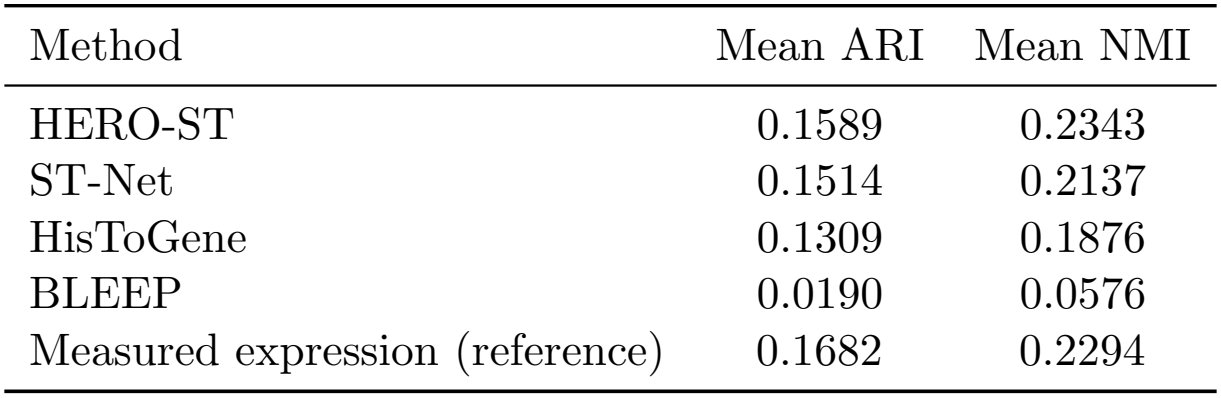
Eight-section HER2 pathology-domain sensitivity analysis using adjusted Rand index (ARI) and normalised mutual information (NMI).

**Table S5:** Complete patient-level Kidney external-baseline overview. Boundary contrast error (BCE) and Pearson correlation coefficient (PCC) are the reported metrics. Effects are oriented so that positive values favour HERO-ST. Global Pearson correlation coefficient (PCC) effects include the pre-specified 0.01 margin tolerance except for the separately tested mclSTExp PCC comparison. *P* values are exact one-sided sign-flip tests except for the two-sided mclSTExp test. Holm adjustment applies separately to the four pre-specified ResSAT/DANet tests and the four mclSTExp global/homogeneous-region tests; HECLIP and TRIPLEX are contextual comparisons.

| Comparator | Metric / Criterion | Effect | *p* | Decision |
|---|---|---|---|---|
| DeepSpot | Interface outperformance | +0.02179 | 9.54 × 10<sup>−7</sup> | Both criteria met |
| DeepSpot | Global PCC within margin | +0.10378 | 9.54 × 10<sup>−7</sup> | Both criteria met |
| ResSAT | Interface outperformance | +0.04524 | 9.54 × 10<sup>−7</sup> | Holm-adjusted *p* = 3.81 × 10<sup>−6</sup> |
| ResSAT | Global PCC within margin | +0.03686 | 1.23 × 10<sup>−4</sup> | Holm-adjusted *p* = 1.23 × 10<sup>−4</sup> |
| DANet | Interface outperformance | +0.06731 | 9.54 × 10<sup>−7</sup> | Holm-adjusted *p* = 3.81 × 10<sup>−6</sup> |
| DANet | Global PCC within margin | +0.10822 | 1.91 × 10<sup>−6</sup> | Holm-adjusted *p* = 3.81 × 10<sup>−6</sup> |
| HECLIP | Interface outperformance | +0.07151 | 9.54 × 10<sup>−7</sup> | Descriptive |
| HECLIP | Global PCC within margin | +0.06381 | 9.54 × 10<sup>−7</sup> | Descriptive |
| TRIPLEX | Interface outperformance | −0.00120 | 0.738 | No detected interface difference |
| TRIPLEX | Global PCC within margin | +0.01165 | 0.033 | Contextual |
| mclSTExp core | Interface BCE | – | – | Not evaluated |
| mclSTExp core | Global PCC outperformance | +0.12448 | 3.81 × 10<sup>−6</sup> | Holm-adjusted *p* = 1.53 × 10<sup>−5</sup> |

**Table S6:** Thirteen new component variants of the frozen confirmatory HERO-ST configuration (Kidney, five seeds, 20 patients). Positive effects indicate deterioration in interface boundary contrast error (BCE) or global Pearson correlation coefficient (PCC), or an increased interface-minus-interior BCE difference (interface BCE: variant minus complete; global PCC: complete minus variant; interface−interior: variant minus complete). Brackets are patient-level bias-corrected and accelerated (BCa) 95% intervals; *p* values are exact two-sided sign-flip tests Holm-adjusted within each evaluation metric across the thirteen new variants. The prior local-difference ablation is separate (Table S1). Residual uniform propagation removes the edge weighter and gate within the adaptive architecture (`uniform_propagation`); uniform graph convolutional network (GCN) replaces the propagator (`graph_fixed`), retaining all five losses. The last column is the area under the receiver operating characteristic curve (AUROC) of the variant’s learned score *b*_*i*_ for separating interface spots from other spots (0.5 = uninformative); these AUROCs are descriptive means over held-out seed–slide evaluations.

| Variant | Interface BCE |  | Global PCC |  | Interface − interior BCE |  | AUROC(*b*) |
|  | Effect [BCa] | Holm *p* | Effect [BCa] | Holm *p* | Effect [BCa] | Holm *p* |  |
|---|---|---|---|---|---|---|---|
| No edge weighter | +0.00097 [−0.00038, 0.00276] | 1 | +0.00233 [−0.00253, 0.00792] | 1 | +0.00081 [−0.00032, 0.00280] | 1 | 0.419 |
| No destination gate | +0.00006 [−0.00121, 0.00175] | 1 | +0.00268 [−0.00279, 0.00850] | 1 | +0.00175 [0.00060, 0.00396] | 0.26 | 0.416 |
| No edge weighter or gate (residual uniform) | −0.00006 [−0.00107, 0.00128] | 1 | −0.00247 [−0.00928, 0.00381] | 1 | +0.00097 [−0.00004, 0.00248] | 1 | 0.422 |
| Uniform GCN + five losses | −0.00159 [−0.00334, 0.00099] | 1 | −0.00082 [−0.00826, 0.00563] | 1 | +0.00287 [0.00077, 0.00605] | 0.43 | 0.421 |
| Source-side gate | −0.00066 [−0.00164, 0.00015] | 1 | −0.00561 [−0.01088, 0.00006] | 0.59 | −0.00020 [−0.00165, 0.00075] | 1 | 0.419 |
| Symmetric gate | +0.00108 [−0.00030, 0.00268] | 1 | −0.00157 [−0.00677, 0.00424] | 1 | +0.00036 [−0.00074, 0.00230] | 1 | 0.418 |
| Penalties on both endpoints | +0.00047 [−0.00066, 0.00211] | 1 | +0.00259 [−0.00303, 0.00917] | 1 | +0.00034 [−0.00092, 0.00250] | 1 | 0.418 |
| Teacher off | +0.00388 [0.00236, 0.00581] | 0.002 | +0.03659 [0.02502, 0.04963] | 5 × 10<sup>−5</sup> | +0.00197 [0.00087, 0.00356] | 0.067 | 0.421 |
| ℒ<sub>cons</sub> off | +0.00426 [0.00181, 0.00662] | 0.034 | +0.00001 [−0.00458, 0.00487] | 1 | −0.00266 [−0.00731, −0.00046] | 0.88 | 0.418 |
| ℒ<sub>nce</sub> off | +0.00082 [−0.00103, 0.00364] | 1 | +0.03538 [0.02601, 0.04804] | 7 × 10<sup>−5</sup> | +0.00210 [0.00016, 0.00530] | 1 | 0.419 |
| ℒ<sub>hn</sub> off | +0.00422 [0.00213, 0.00615] | 0.010 | −0.00345 [−0.01183, 0.00572] | 1 | −0.00070 [−0.00264, 0.00108] | 1 | 0.423 |
| Random negatives | +0.00165 [0.00038, 0.00295] | 0.22 | −0.00902 [−0.01496, −0.00336] | 0.084 | +0.00037 [−0.00067, 0.00196] | 1 | 0.419 |
| Teacher supervised against **y** | +0.00406 [0.00229, 0.00622] | 0.005 | +0.01317 [0.00570, 0.02140] | 0.050 | +0.00021 [−0.00329, 0.00226] | 1 | 0.418 |
| Complete model (absolute) | BCE 1.00295 |  | PCC 0.11905 |  | interior BCE 1.00918 |  | 0.41 |

**Table S7:** Departures of the Kidney baseline implementations from their published configurations. “Here” refers to the shared protocol of this study (patient-disjoint splits, training-only panel of 512 highly variable genes (HVGs), shared normalization, five seeds). GCN denotes graph convolutional network. Retrieval settings were verified against the actual runner and archived Kidney fidelity manifest for mclSTExp, and against the adapter, archived manifest, and five seed-level training records for HECLIP.

| Method | Published configuration | Here | Reason / consequence |
|---|---|---|---|
| DeepSpot | Pathology foundation-model features (UNI, Phikon, or H-optimus-0); Adam 10<sup>−4</sup>, weight decay 10<sup>−6</sup>, batch 1,024; early stopping; nested leave-one-patient-out with inner 3-fold hyper-parameter search; 5,000 genes | Frozen Inception-v3 centre/subspot/neighbour features; 10 ensemble members; 512-d; dropout 0.3; MSE; 10 epochs; AdamW; 512 HVGs | Official spot-level core was run with its default encoder; the encoder and budget mismatch favours HERO-ST on global PCC. Addressed by the backbone- and budget-matched reruns in Table S8, which reverse the global-PCC ordering. |
| mclSTExp | DenseNet-121; two-layer Transformer (8 heads × 64); 256-d; temperature 1; AdamW 10<sup>−4</sup>, weight decay 10<sup>−3</sup>, batch 128; 90 epochs; top-*k* retrieval | Source-faithful core with the same settings; top-200 cosine retrieval with inverse-square L2 aggregation; Phikon-v2-matched variant replaces DenseNet-121 only | Retrieval-based method; interface BCE was not included in the frozen mclSTExp comparison (retrieval predictions can in principle be scored on this metric). Backbone-matched variant isolates the encoder. |
| HECLIP | timm ResNet-50; 15 epochs; 3,500 HEG/HVG; Harmony correction; leave-one-slice-out; top-*K* retrieval | ResNet-50; 15 epochs; batch 128; top-50 cosine retrieval with uniform averaging; shared 512-HVG panel; no Harmony; patient-disjoint splits | Gene panel and split protocol unified with the other baselines; Harmony omitted because the shared protocol applies training-fitted standardization. |
| TRIPLEX | Ciga-pretrained ResNet-18 extractors; 250 genes; Adam 10<sup>−4</sup>; batch 128; 200-epoch cap; patience 20 | Target view through the upstream model; neighbour and global views from pinned UNI-v1 tokens; AdamW; 200-epoch cap; patience 10; 512 HVGs | The current official repository uses UNI features; this encoder change limits attribution of performance differences to the architecture alone. No interface-BCE difference from HERO-ST was detected; equivalence was not tested. |
| ResSAT | Fine-tuned ResNet-50 with Fourier coordinate features; 50-d Harmony PCA targets of ∼2,000 HVGs; nested leave-one-section-out | Official code; 100 epochs; patience 10; direct 512-HVG regression under the shared protocol; patient-disjoint splits | Target space unified so that interface BCE and PCC are computed on the same genes as all other methods. |
| DANet | DenseNet-121; 25 epochs; batch 256 | DenseNet-121; 25 epochs; batch 256; shared 512-HVG panel | Only the gene panel and splits differ. |
| Patch-only; uniform GCN | – | Shared frozen Phikon-v2 features; patch-only and plain uniform GCN each use ℒ<sub>het</sub> only | Internal controls. The separate uniform GCN trained with all five losses in Table S6 had no detectable difference from HERO-ST on interface BCE or global PCC; this does not establish equivalence. |

**Table S8:** Backbone- and budget-matched DeepSpot comparators (Kidney, five seeds, 20 patients). HERO-ST (frozen confirmatory checkpoints) has interface boundary contrast error (BCE) 1.0029 and global Pearson correlation coefficient (PCC) 0.1190. Effects are oriented so that positive values favour HERO-ST; brackets are patient-level bias-corrected and accelerated (BCa) 95% intervals; *p* values are exact sign-flip tests Holm-adjusted across the three new variants within each evaluation metric. PCC effects and their tests are unshifted comparisons, not tests against the 0.01 non-inferiority margin. The first row retains the pre-specified protocol comparison effects from Table S5; its descriptive DeepSpot BCE 1.0247 comes from the post hoc diagnostic reaggregation of the frozen predictions, whereas the original confirmatory descriptive BCE was 1.0241. This reaggregation does not replace the confirmatory effects or decisions.

| DeepSpot variant | BCE | PCC | BCE advantage [BCa] | Holm *p* | PCC difference [BCa] | Holm *p* |
|---|---|---|---|---|---|---|
| Inception-v3, 10 ep (protocol) | 1.0247 | 0.0253 | +0.02179 [0.01663, 0.02907] | – | +0.09378 [0.07259, 0.11829] | – |
| Phikon-v2, 10 ep (backbone-matched) | 1.0200 | 0.0974 | +0.01703 [0.01341, 0.02186] | 5.7 × 10<sup>−6</sup> | +0.02164 [0.01248, 0.03320] | 9.0 × 10<sup>−4</sup> |
| Phikon-v2, 30 ep (backbone- and budget-matched) | 1.0198 | 0.1281 | +0.01686 [0.01147, 0.02378] | 5.7 × 10<sup>−6</sup> | −0.00909 [−0.01744, −0.00132] | 0.046 |
| Inception-v3, 30 ep (budget-matched) | 1.0422 | 0.0627 | +0.03922 [0.03354, 0.04702] | 5.7 × 10<sup>−6</sup> | +0.05634 [0.04022, 0.07109] | 4.6 × 10<sup>−5</sup> |

**Table S9:** HER2 pathologist-annotation interfaces (secondary, exploratory). Jump retention (JR) and direction cosine (DC) are reported alongside BCE. Interface edges are six-nearest-neighbour (6-NN) pairs with different pathologist labels; interior edges are pairs with identical labels. Boundary contrast error (BCE) is computed on the training-normalized 512-gene panel from archived per-spot predictions; the zero-jump reference is 1.0. Means are over the six comparator-aligned sections (B1, C1, D1, E1, F1, G2); “wins” counts sections on which HERO-ST had lower interface BCE than the comparator, with the exact two-sided six-section sign-flip *p* value. The eight-section sensitivity set gave the same ordering (interface BCE 1.0139, 1.2386, 1.0337, and 1.0420).

| Method | Interface BCE | Interior BCE | Interface JR | Interface DC | HERO-ST wins |
|---|---|---|---|---|---|
| HERO-ST | 1.0119 | 1.0159 | 0.114 | 0.095 | – |
| ST-Net | 1.2374 | 1.2532 | 0.638 | 0.042 | 6/6 (*p* = 0.031) |
| HisToGene | 1.0322 | 1.0320 | 0.136 | 0.026 | 6/6 (*p* = 0.031) |
| BLEEP | 1.0282 | 1.0262 | 0.081 | 0.007 | 3/6 (*p* = 0.41) |

**Table S10:** Gradient flow of the five active losses in the frozen confirmatory configuration. “Yes” means the module receives gradient from that loss; sg denotes a stop-gradient. The teacher cross-attention and fusion modules receive no gradient from any active loss.

| Module | ℒ<sub>het</sub> | ℒ<sub>cons</sub> | ℒ<sub>nce</sub> | ℒ<sub>hn</sub> | ℒ<sub>ld</sub> |
|---|---|---|---|---|---|
| Phikon-v2 backbone | frozen | frozen | frozen | frozen | frozen |
| Image projection and morphology head | yes | yes | yes | yes | yes |
| Attenuation head (*b*) and complexity head (*c*) | yes (through edge weights and gate) | yes (through **H**<sup>img</sup>) | yes (through **H**<sup>img</sup>) | yes (through **H**<sup>img</sup>; edge selection is non-differentiable) | yes (through *w*<sub>*ij*</sub> and ***μ***) |
| Edge weighter (*a*<sub>*s*</sub>, *a*<sub>*m*</sub>, *a*<sub>*b*</sub>, *a*<sub>*c*</sub>) and gate (*κ*, *β*) | yes | yes | yes | yes | yes |
| Message/update projections **W**<sub>*m*</sub>, **W**<sub>*u*</sub> | yes | yes | yes | yes | yes |
| Mean head **W**<sub>*μ*</sub> | yes | yes (student side only) | no | no | yes |
| Log-variance head | yes | no | no | no | no |
| Expression encoder MLP (**H**<sup>expr</sup>) | no | no (sg) | yes | no | no |
| Teacher cross-attention and fusion | no | no (sg) | no | no | no |

## Supplementary Figures

**Figure S1:**
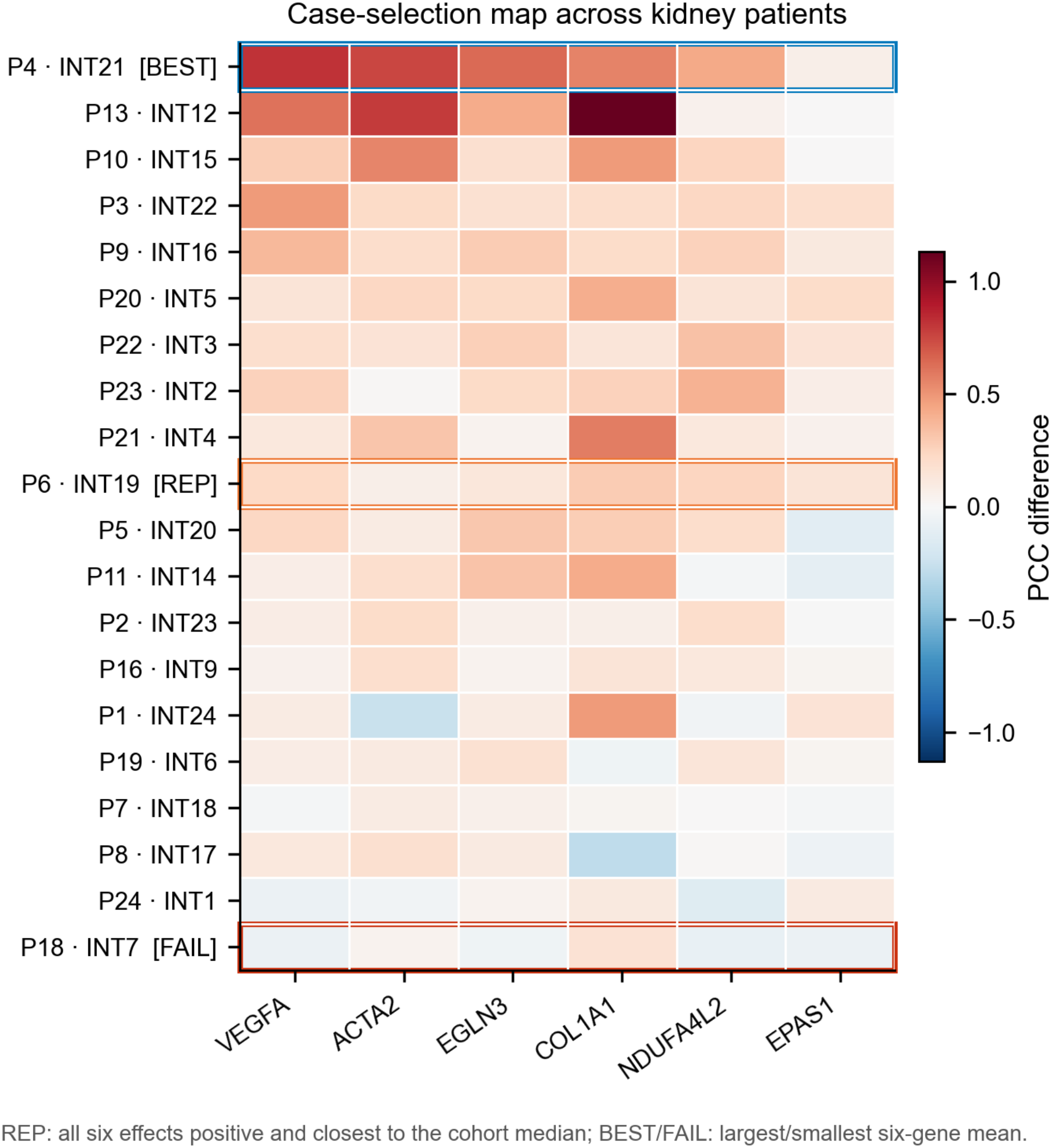
Pre-defined selection map for Kidney spatial examples. Cells show patient-level Pearson correlation coefficient (PCC) differences between HERO-ST and DeepSpot for the six markers, with patients ordered by their six-gene mean. The representative case (Patient 6, INT19) was the all-positive patient whose six-gene mean was closest to the cohort median; the best and failure cases were the largest and smallest six-gene means, respectively. The outlined rows make the example-selection rule visible rather than treating any single map as statistical evidence.

**Figure S2:**
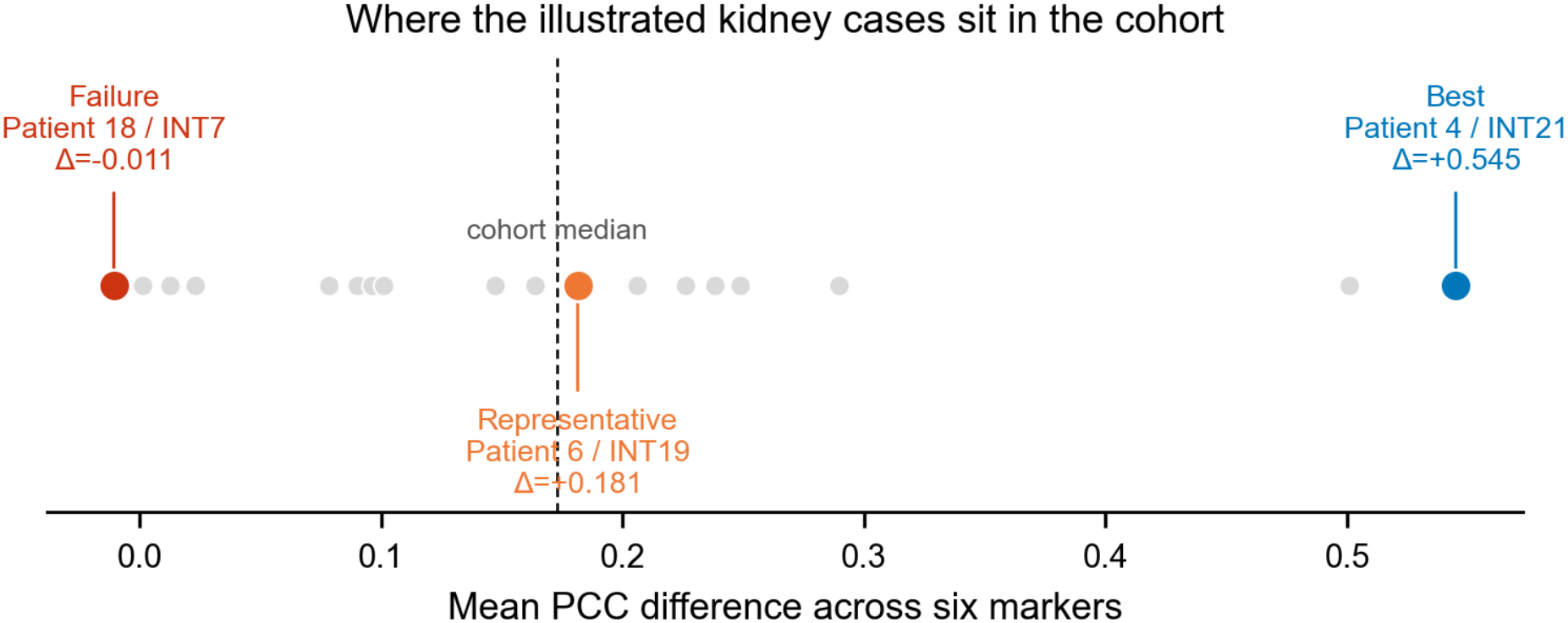
Cohort position of the selected Kidney cases. Grey points show the patient-level mean HERO-ST-minus-DeepSpot Pearson correlation coefficient (PCC) difference across the six preselected markers. Patient 6 (INT19) is the pre-defined representative case, Patient 4 (INT21) is the best case used in main-text Figure 2, and Patient 18 (INT7) is the failure case. The dashed line marks the cohort median.

**Figure S3:**
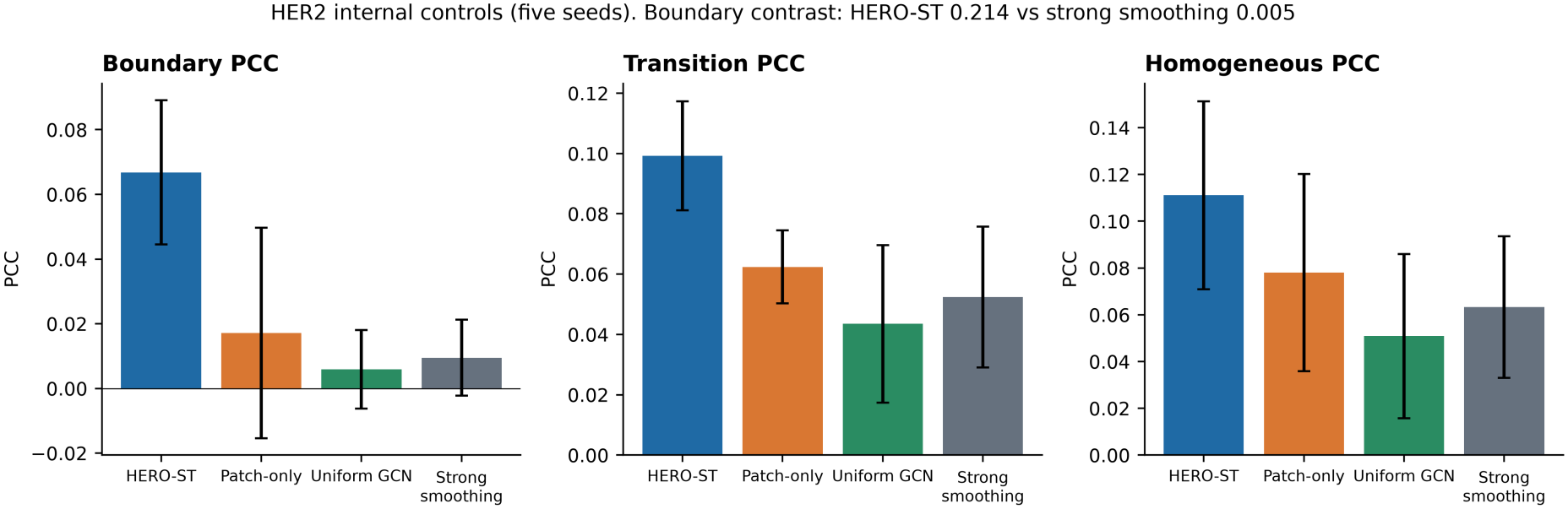
HER2 internal smoothing controls. Mean zone-stratified Pearson correlation coefficient (PCC) across five seeds for HERO-ST, patch-only regression, uniform graph context, and deliberate strong smoothing on the Andersson HER2 cohort. Error bars are across-seed standard deviations. Strong smoothing collapses boundary contrast while HERO-ST does not.

**Figure S4:**
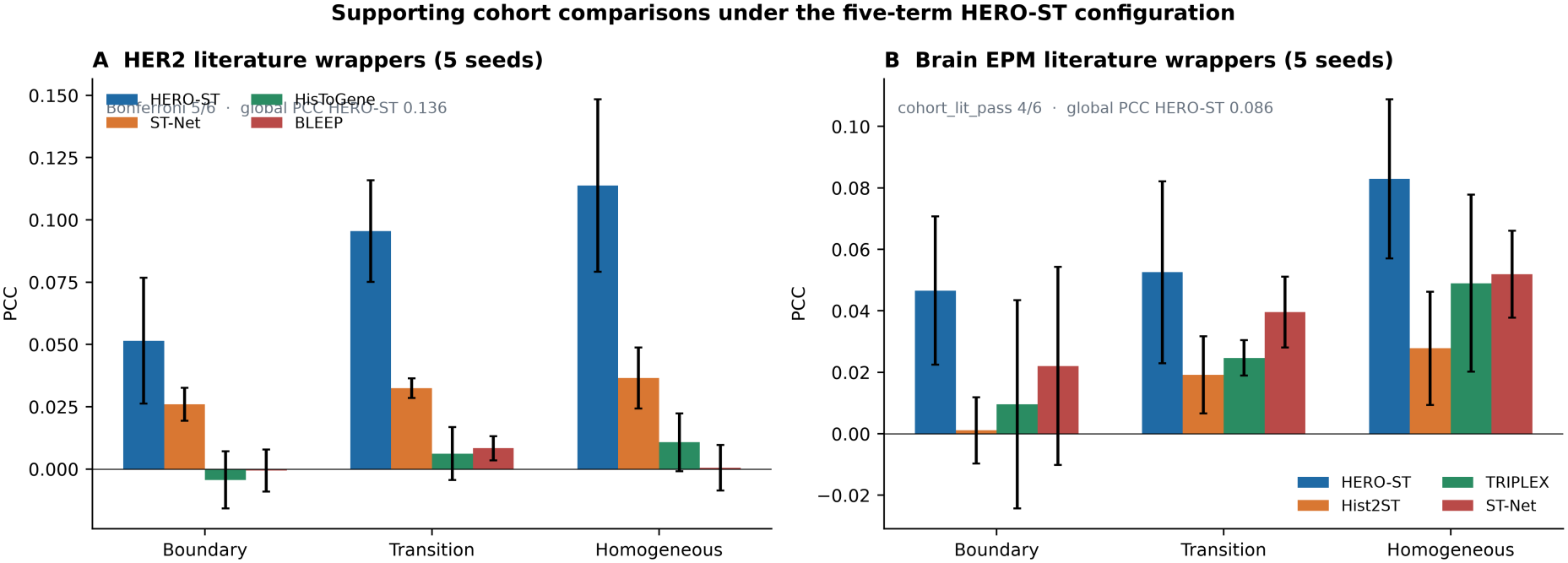
Additional HER2 and Brain EPM literature comparisons. Mean per-zone Pearson correlation coefficient (PCC) across five seeds for HERO-ST and protocol-matched reimplementations of ST-Net, HisToGene, BLEEP, Hist2ST, and TRIPLEX under the shared evaluation protocol. Error bars are across-seed standard deviations. These panels are complementary evaluations, not additional primary Kidney tests.

**Figure S5:**
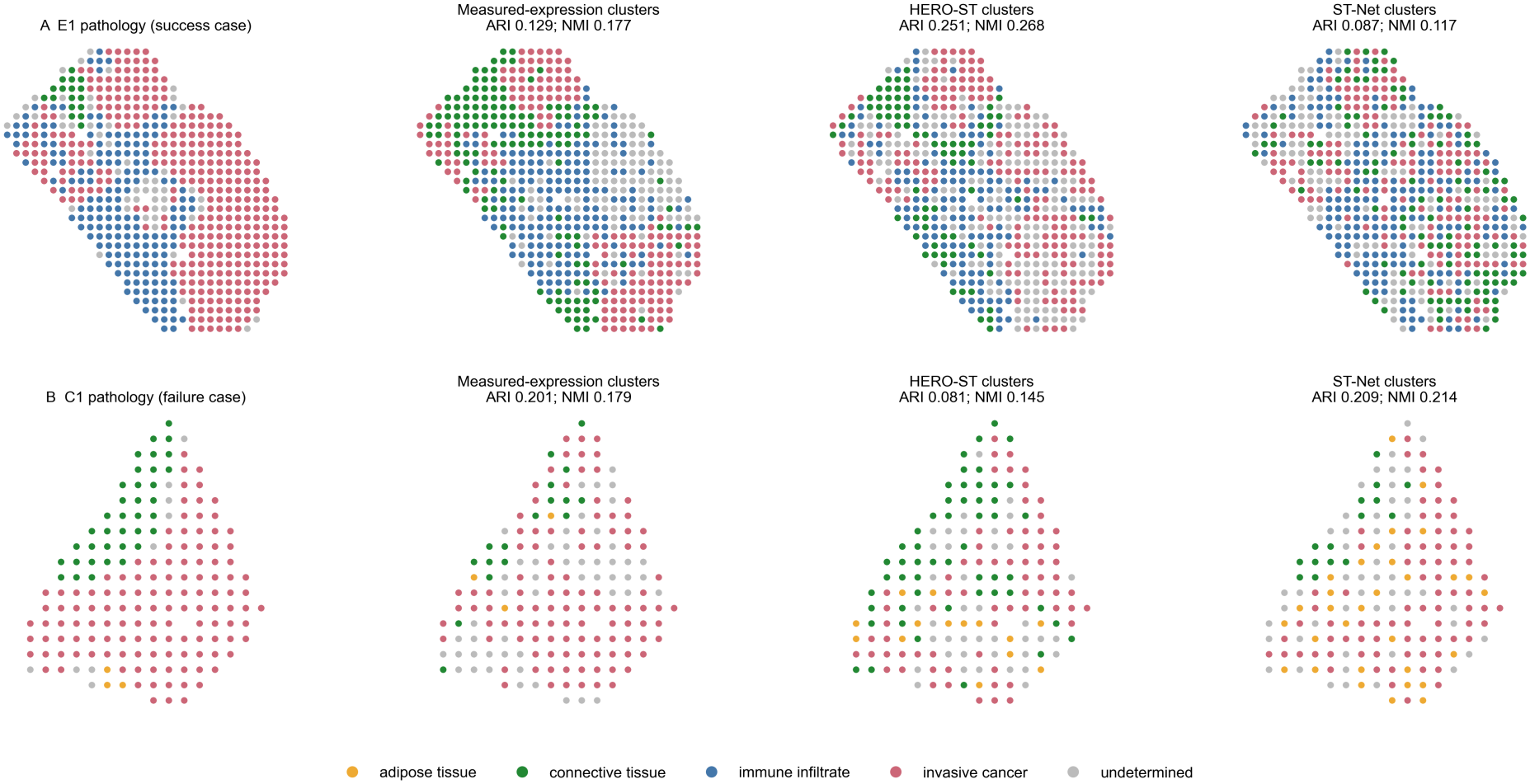
HER2 spatial-domain maps anchored to the complete section-level analysis. This is the full-resolution companion to the main-text HER2 pathology-domain figure. (A) E1, the pre-recorded success case: pathology labels and measured-expression, HERO-ST, and ST-Net clusters. (B) C1, the pre-recorded failure case. Cluster colours were assigned to pathology-label colours by maximum-overlap matching for display only; adjusted Rand index (ARI) and normalised mutual information (NMI) were calculated from the original cluster assignments. The cases are secondary and do not replace the six-section ARI/NMI comparison.

**Figure S6:**
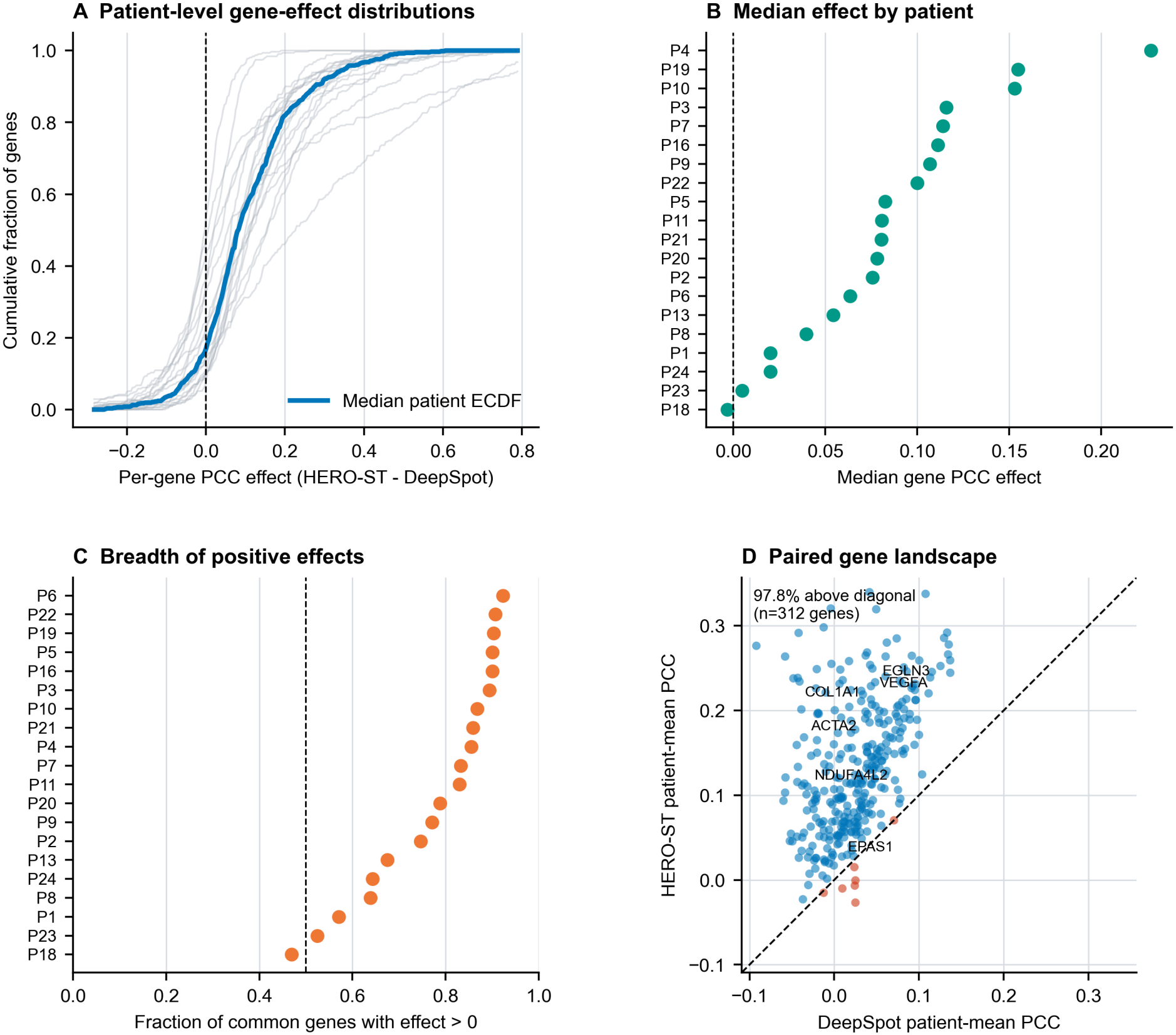
Patient-aggregated Kidney gene-level Pearson correlation coefficient (PCC) effects for HERO-ST versus DeepSpot over the common cross-seed gene panel. (A) Grey curves are patient-specific empirical cumulative distributions and the blue curve is their pointwise median. (B) Median per-gene effect for each patient. (C) Fraction of common genes with positive HERO-ST-minus-DeepSpot PCC for each patient. (D) Paired absolute PCC landscape after equal-weight patient aggregation for each gene; blue and red points fall above and below the identity line, respectively, and the six preselected markers are labelled. Seeds were averaged within slides and slides within patients before plotting. The distributions are descriptive; genes are not independent inferential units and no gene-level test was performed.

**Figure S7:**
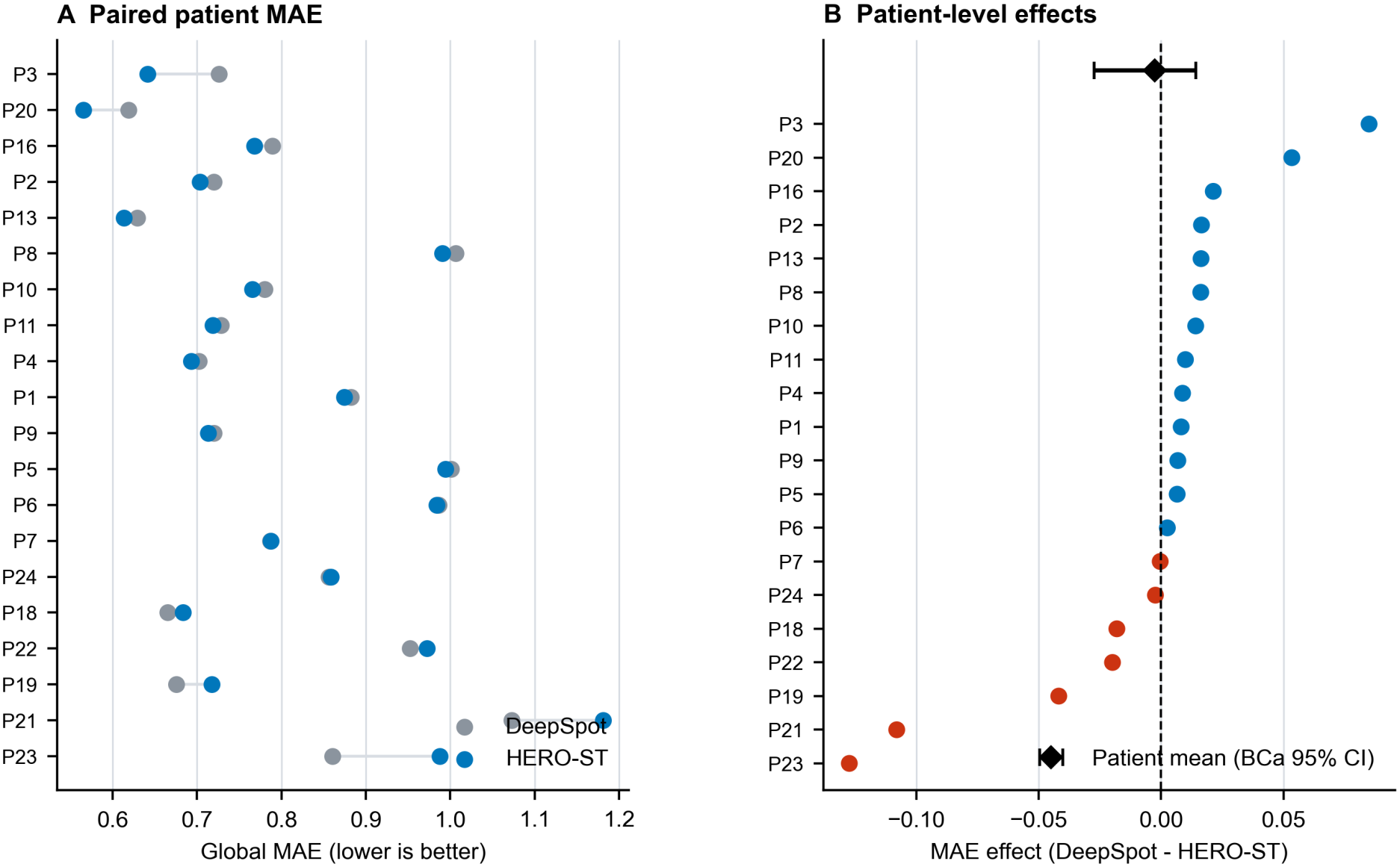
Secondary patient-level global mean absolute error (MAE) comparison between HERO-ST and DeepSpot on the shared normalized Kidney targets. (A) Paired patient MAE after averaging seeds within slides and slides within patients; lower is better. (B) Patient effects oriented as DeepSpot minus HERO-ST, so positive values favour HERO-ST. The black diamond and interval show the equal-weight patient mean and bias-corrected and accelerated (BCa) 95% interval. The interval crosses zero and the exact two-sided sign-flip test was not significant (*p* = 0.816). Spots and genes were not treated as independent replicates, and this post hoc compatibility analysis was not part of the pre-specified primary comparison set.

**Figure S8:**
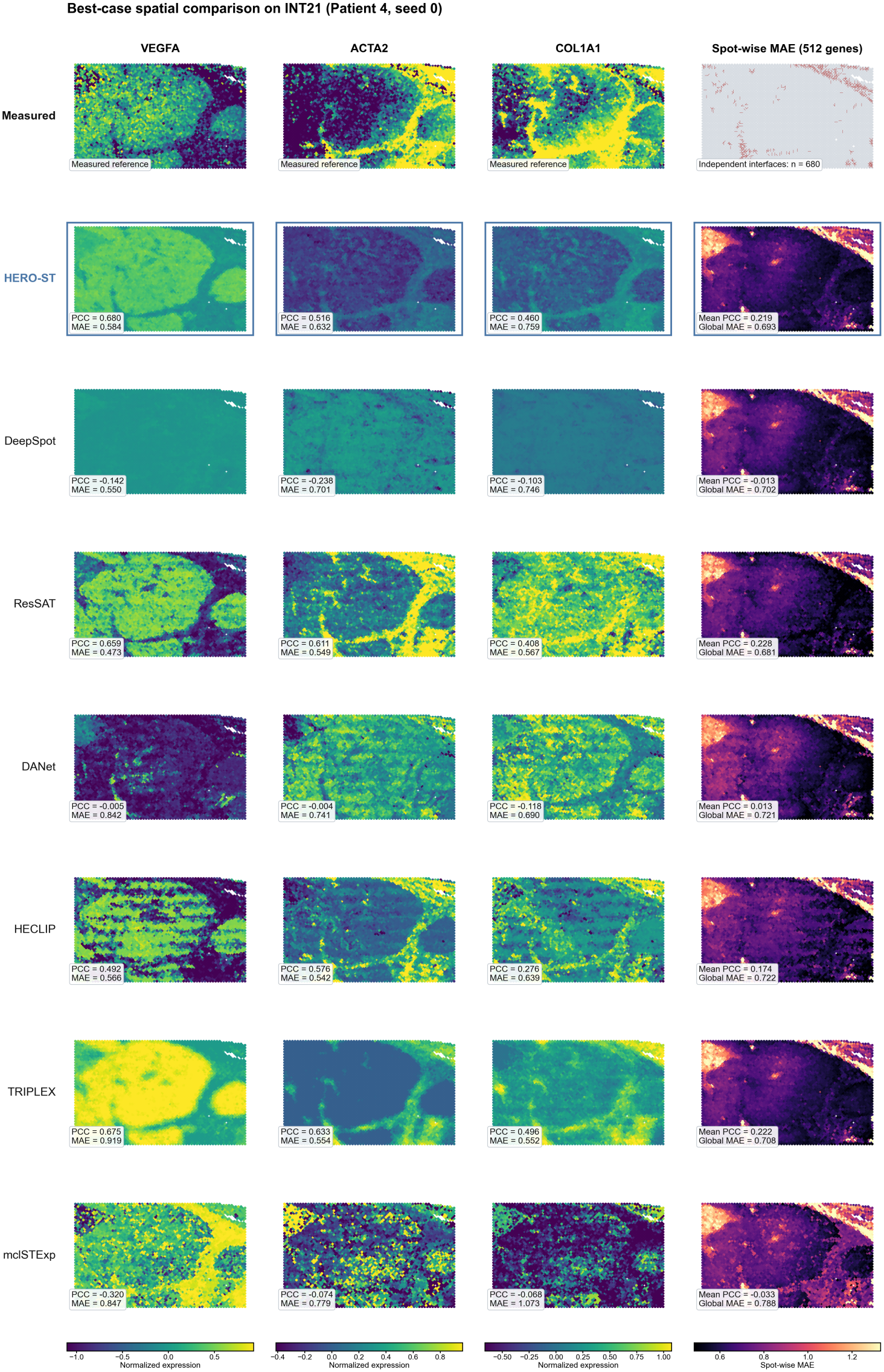
Best-case spot-level Kidney comparison across all external baselines with per-map metrics. Rows show measured expression, HERO-ST, DeepSpot, ResSAT, DANet, HECLIP, TRIPLEX, and the mclSTExp paper-core reimplementation on INT21 (Patient 4, seed 0); columns show VEGFA, ACTA2, COL1A1, and spot-wise mean absolute error (MAE). Every predicted gene map reports Pearson correlation coefficient (PCC) and MAE computed across the 4,960 spots. In the final column, colour encodes each spot’s MAE averaged across the shared 512-gene panel, while the labels report slide-level mean per-gene PCC and global MAE. Expression limits are shared across all methods within each gene, and the spot-wise MAE scale is shared across all prediction methods. INT21 remains the best case selected by the six-marker mean HERO-ST-minus-DeepSpot PCC advantage; the additional rows broaden the qualitative comparison but do not redefine the selection rule.

**Figure S9:**
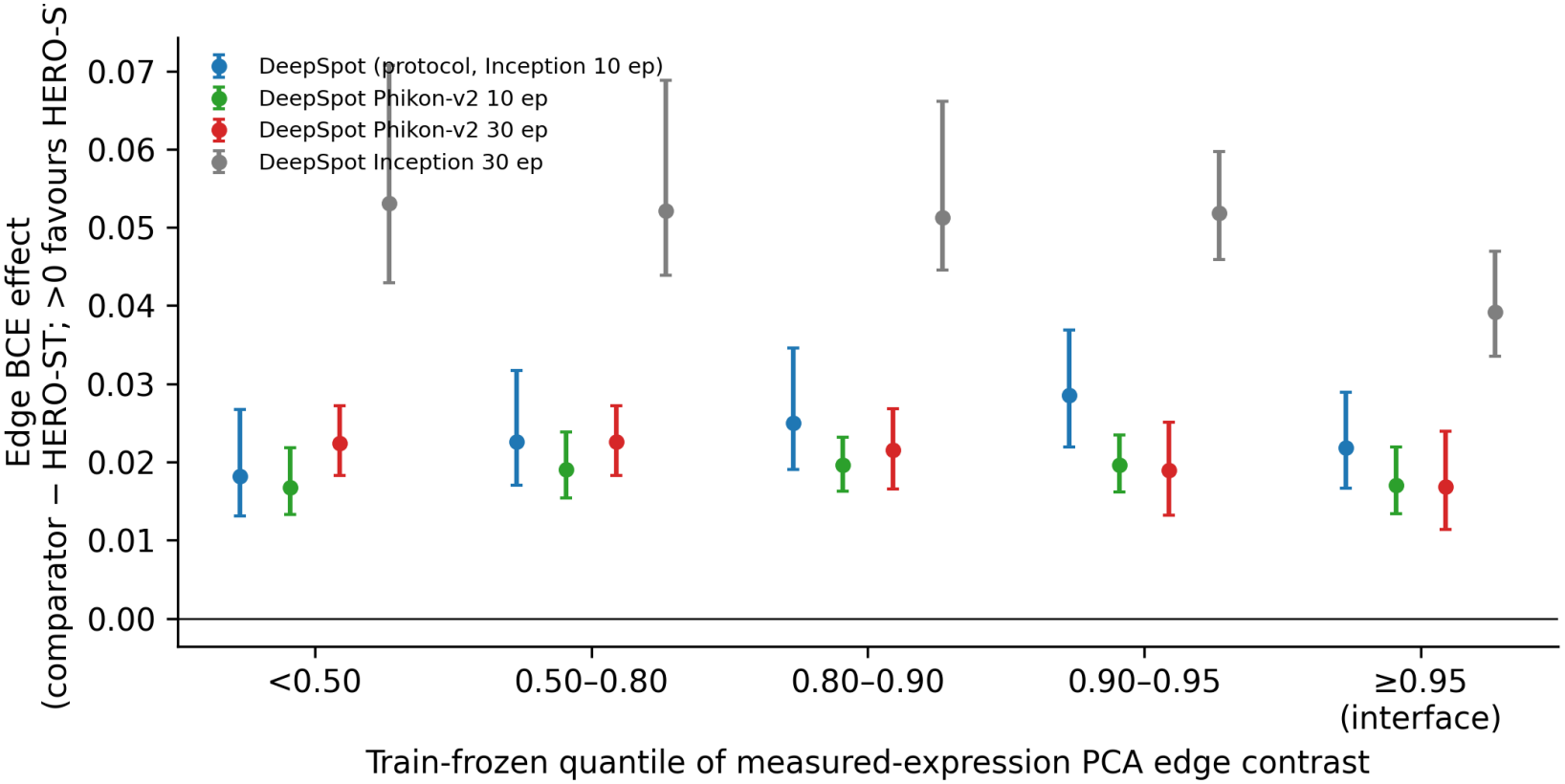
Contrast-stratified edge boundary contrast error (BCE) effects. All undirected six-nearest-neighbour (6-NN) edges on held-out Kidney slides were assigned to five strata by the train-frozen quantile of measured-expression principal component analysis (PCA) edge contrast; the ≥ 0.95 stratum is the primary interface set. Points are equal-weight patient means of the comparator-minus-HERO-ST BCE effect (positive favours HERO-ST) with patient-level bias-corrected and accelerated (BCa) 95% intervals, for the protocol DeepSpot and the three matched DeepSpot variants of Table S8. The advantage is present in every stratum; against the protocol DeepSpot it rises weakly with contrast (trend *p* = 0.070) and against the matched DeepSpot it falls weakly (trend *p* = 0.084), so no interface-specific concentration is established.

**Figure S10:**
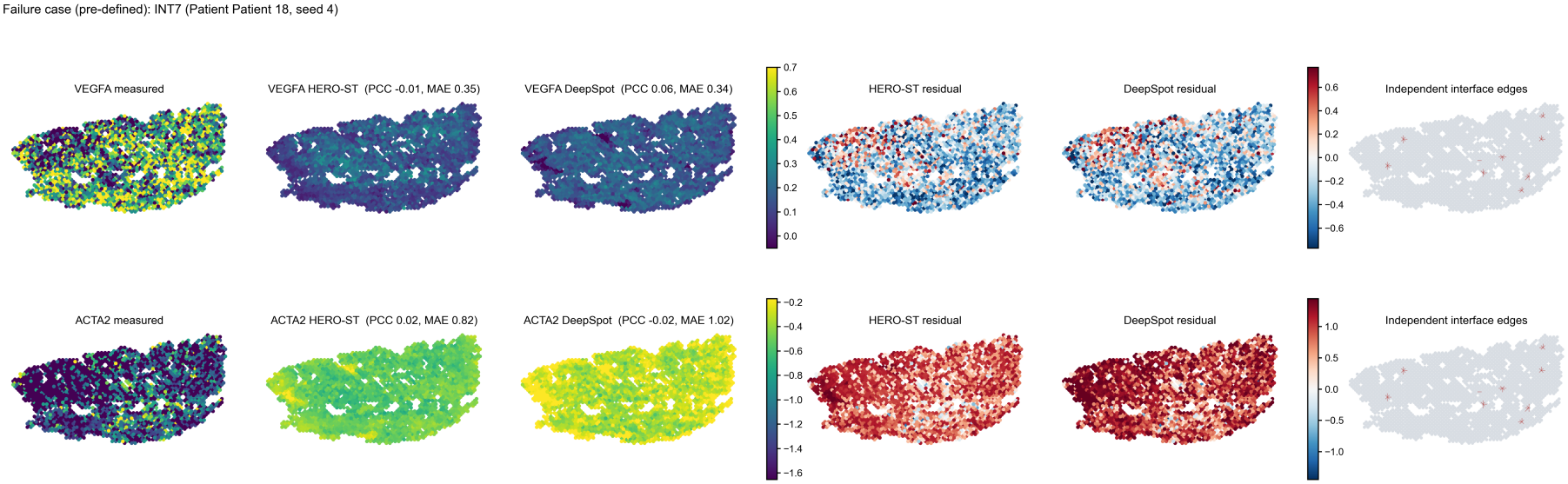
Pre-recorded failure case. Measured expression, HERO-ST, DeepSpot, signed residuals, and independent molecular-interface edges for VEGFA and ACTA2 on test section INT7 (Patient 18, seed 4; 2,361 spots; 52 interface edges). Patient 18 had the smallest six-marker mean effect and a slightly negative median gene effect (Figure S6). Neither method recovers the two markers here (per-map Pearson correlation coefficient (PCC) and mean absolute error (MAE) are printed in the titles), and the small number of interface edges makes the section uninformative for the interface metric; the case is shown for completeness of the pre-defined selection rule.

## Notes

### Competing Interest Statement

The authors have declared no competing interest.

